# Activating and inhibitory phosphorylation of glycogen synthase kinase-3 in the Tg2576 mouse model of Alzheimer’s disease

**DOI:** 10.64898/2026.12.07.772094

**Authors:** Runxuan Lin, Hattapark Dejakaisaya, Anna Harutyunyan, Patrick Kwan, Nigel C. Jones

## Abstract

**Background:** Glycogen synthase kinase-3 (GSK-3) is a major tau kinase and a proposed link between amyloid-β and tau pathology in Alzheimer’s disease (AD), yet whether mutant amyloid-β protein precursor (AβPP) overexpression activates GSK-3 in vivo remains unsettled.

**Objective:** We aimed to define the regulatory phosphorylation profile of GSK-3, together with Akt and tau in the same pathway, in the cortex and hippocampus of the Tg2576 mouse model of AD.

**Methods:** Male Tg2576 mice and wild-type (WT) littermates were studied in separate cohorts at 6 and 12 months of age (n = 6–8 per genotype). Total and site-phosphorylated GSK-3α/β, Akt and tau were quantified by conventional and capillary immunoblotting. Region specificity was tested.

**Results:** At 6 months in Tg2576 mice, cortical GSK-3 carried more phosphorylation at both the inhibitory serine sites (Ser21, Ser9) and the activating tyrosine sites (Tyr279, Tyr216), with total GSK-3 unchanged, compared to WT. Hippocampal GSK-3 also showed an increase in serine phosphorylation. However, Akt expression and Thr308 phosphorylation were unchanged in both regions. At 12 months, cortical (but not hippocampal) tyrosine phosphorylation remained higher with unchanged total GSK-3.

**Conclusions:** Overexpression of mutated AβPP changes GSK-3 regulation by region: in cortex, activating and inhibitory phosphorylation rise together at 6 months, and the tyrosine increase persists at 12 months; in hippocampus, only inhibitory phosphorylation rises. Neither pattern matches the uniform activation assumed by the GSK-3 hypothesis.

## Introduction

It is estimated that 57.4 million people were living with dementia worldwide in 2019, and this number is projected to reach 152.8 million by 2050.^1^ Clinically, AD is characterised by progressive memory loss, cognitive decline and behavioural changes. Pathologically, AD is defined by extracellular plaques composed of amyloid-β (Aβ) and intracellular neurofibrillary tangles composed of hyperphosphorylated tau.^2^ The amyloid cascade hypothesis proposes that Aβ accumulation acts upstream of tau pathology and neurodegeneration.^3^

Glycogen synthase kinase-3 (GSK-3) has emerged as a potential mediator of AD pathology, particularly through its role in tau phosphorylation.^4,5^ Originally identified as a regulator of glycogen metabolism, GSK-3 is a multifunctional serine/threonine kinase whose activity is governed by phosphorylation at distinct regulatory sites.^6–10^ Importantly, these sites exert opposing effects on kinase activity, complicating the interpretation of GSK-3 signalling in AD. Phosphorylation of Ser21 on GSK-3α and Ser9 on GSK-3β, mediated by kinases including Akt, inhibits GSK-3 activity.^9,10^ This occurs because the phosphorylated N-terminus occupies the binding pocket for primed substrates,^11^ thereby limiting phosphorylation of substrates such as tau at Ser396^12^ (Fig. 1B). In contrast, Tyr279 phosphorylation of GSK-3α and Tyr216 phosphorylation of GSK-3β are associated with full kinase activity in the absence of inhibitory serine phosphorylation. These tyrosine sites are autophosphorylated, so they represent the more stable, active pool of GSK-3 rather than a transient response to an upstream kinase^8,13,14^ (Fig. 1A). In brain, most GSK-3β is phosphorylated at Tyr216, whereas only a minority is phosphorylated at Ser9, and the balance between these phospho-isotypes varies with brain region and age.^15^ Thus, the regulatory state of GSK-3 cannot be inferred from phosphorylation at a single site, highlighting the importance of examining both inhibitory and activating phosphorylation alongside total protein expression.^15^

**Figure 1.**
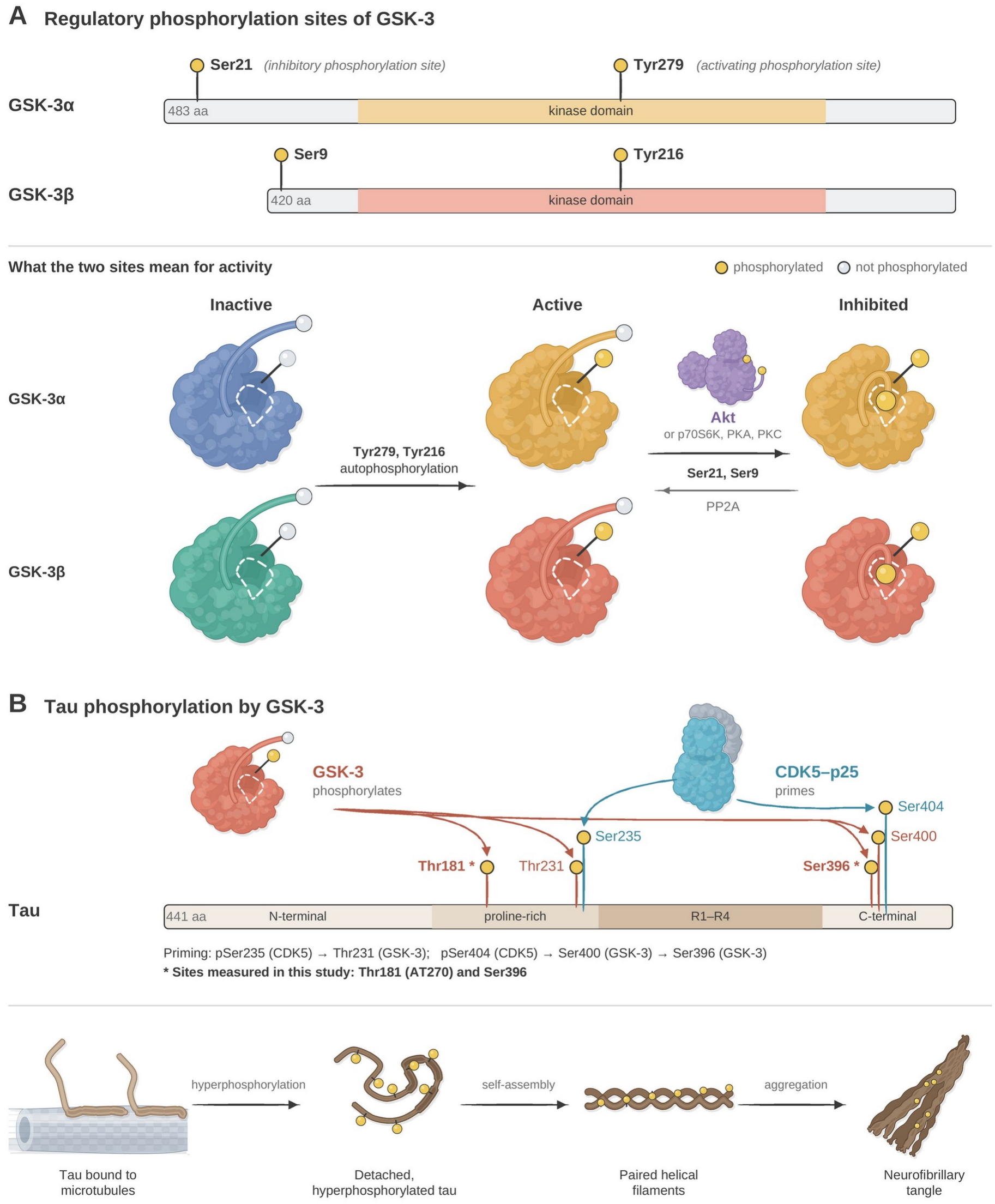
The Akt/GSK-3/tau pathway. (A) Regulatory phosphorylation of GSK-3. Domain maps of GSK-3α and GSK-3β show the inhibitory N-terminal serine sites (Ser21, Ser9) and the activating tyrosine sites (Tyr279, Tyr216). Each isoform is shown in three forms. Inactive: neither site is phosphorylated. Active: Tyr279 or Tyr216 is autophosphorylated with a free substrate-binding pocket. Inhibited: Akt phosphorylates Ser21 or Ser9, and the phosphorylated N-terminus folds into the pocket that binds the priming phosphate of a substrate. PP2A removes this phosphate. (B) Tau phosphorylation by GSK-3. GSK-3 phosphorylates substrates after the residue four positions towards the C-terminus has been phosphorylated, which is a process called priming. CDK5 phosphorylates Ser235, which primes GSK-3 phosphorylation of Thr231.^16^ CDK5 also phosphorylates Ser404, which primes Ser400. pSer400 then primes Ser396, which allows GSK-3 to phosphorylate two sites in sequence.^17^ Arrows are coloured by kinase (GSK-3, red; CDK5–p25, blue), and asterisks mark the sites measured in this study. Bottom: hyperphosphorylated tau detaches from microtubules and self-assembles into paired helical filaments, which aggregate into neurofibrillary tangles. The illustration was drawn using Canva.

GSK-3 has been proposed as the link between Aβ and tau pathology,^18^ a proposal named the ‘GSK-3 hypothesis of AD’.^4^ However, the supporting evidence comes primarily from cells. GSK-3 phosphorylates multiple AD-relevant tau sites^19,20^ (Fig. 1B). Aβ activates GSK-3 in cultured neurons.^21^ One study reported that soluble Aβ blunts insulin receptor signalling to Akt,^22^ which would reduce GSK-3 inhibition from Akt. Additionally, Aβ42 binds GSK-3α directly.^18^ Preclinical GSK-3 inhibition reduces tau and amyloid pathology, whereas clinical translation has been less clear.^23–25^ Two questions are therefore central to the hypothesis. First, how much of the tau phosphorylation in AD brain depends on GSK-3 *in vivo*, as distinct from what GSK-3 displays *in vitro*? Second, does Aβ consistently increase GSK-3 activity *in vivo*?

Both questions remain unclear, because the *in vivo* evidence does not point in one direction. Mice expressing the AβPP intracellular domain (AICD) show GSK-3 activation.^26,27^ The hippocampus of 5XFAD mice loses inhibitory Ser9 phosphorylation from 4 months,^28^ while inhibition of GSK-3 can modulate Aβ production,^29^ suggesting a potential bidirectional interaction. The change of GSK-3 activity and level in AD also remains unsettled. In human AD cortex, active Tyr216-phosphorylated GSK-3β accumulates in neurons before tau tangling occurs,^30^ but inhibitory Ser9 phosphorylation and active Akt increase as well.^31,32^ Post-mortem brains contain more GSK-3 protein without a corresponding increase in enzyme activity.^33^ In summary, whether GSK-3 acts in AD through a higher total level, a larger active pool or a change in its inhibitory input is largely unanswered. The answer may depend on brain region and disease stage. Whether AβPP overexpression produces a consistent, stage-dependent change in the regulatory state of GSK-3 *in vivo* is also unknown.

In this study, we attempt to address this question in Tg2576 mice, a widely characterised AβPP transgenic model.^34^ These mice overexpress human AβPP harbouring the Swedish mutation (KM670/671NL), which favours amyloidogenic cleavage and increases Aβ40 and Aβ42 production. Their pathology is described in stages: soluble Aβ assemblies and memory deficits appear from approximately 5–6 months,^35,36^ whereas insoluble Aβ begins to accumulate at around 6–7 months and diffuse plaques are evident by 12 months.^37^ We therefore profiled total GSK-3α/β with both regulatory sites, together with upstream Akt and downstream tau, in cortex and hippocampus of the same Tg2576 and WT mice, in separate cohorts at 6 months (soluble Aβ with less histopathology) and at 12 months (a plaque-bearing stage). Region specificity was tested formally as a genotype × region interaction, rather than by comparing significance between regions.^38^

## Materials and Methods

### Animals

All procedures involving animals were approved by the Alfred Research Alliance Animal Ethics Committee (project number E/1869/2018/M) and conducted in accordance with the Australian code for the care and use of animals for scientific purposes. Male Tg2576 mice and C57BL/6 × SJL wild-type (WT) littermates were obtained from our breeding colony at the Department of Neuroscience, Monash University, Melbourne, Australia.^39^ The 6-month cohort comprised seven Tg2576 and seven WT mice; the 12-month cohort comprised six Tg2576 and eight WT mice. Genotyping was performed in-house by genomic DNA extraction from tail biopsies, followed by PCR and agarose gel electrophoresis.^40^ PCR used APP primers (Fwd (5’ to 3’): CTG ACC ACT CGA CCA GGT TCT GGG T; Rev (5’ to 3’): GTG GAT AAC CCC TCC CCC AGC CTA GAC CA, Thermo Fisher Scientific, Scoresby, VIC, Australia) and β-actin primers (Fwd (5’ to 3’): CGG AAC CGC TCA TTG CC; Rev (5’ to 3’): ACC CAC ACT GTG CCC ATC TA, Thermo Fisher Scientific, Scoresby, VIC, Australia).

### Tissue collection and preparation

At the predetermined age, animals were euthanised with a lethal dose (80 mg/kg) of pentobarbitone (Provet, Victoria, Australia) under anaesthesia (5% isoflurane). Brains were rapidly collected and dissected on ice. Cortical and hippocampal tissues were collected and snap-frozen in liquid nitrogen. All samples were stored at −80 °C.

Tissues were pulverised on dry ice using a mortar and pestle. After weighing, 20 µL of 5% sodium dodecyl sulphate (SDS, Sigma-Aldrich, Bayswater, VIC, Australia) was added per 1 mg of pulverised tissue. Samples were then homogenised and denatured. Protein concentrations were measured with a bicinchoninic acid (BCA) assay kit (Thermo Fisher Scientific, Scoresby, VIC, Australia) following the manufacturer’s instructions and adjusted to a final concentration of 1 µg/µL for immunoblotting.

### Immunoblotting

Protein levels were assessed using conventional immunoblotting and the Simple Western WES microfluidic system (ProteinSimple). Conventional immunoblotting was used for total GSK-3 and inhibitory p-GSK-3α (Ser21) and p-GSK-3β (Ser9) at 6 months. WES was used for Tyr279- and Tyr216-phosphorylated GSK-3, Akt, tau and, at 12 months, all GSK-3 endpoints. The immunoblotting method was changed to WES because sample lysate was limited. Every target was measured with GAPDH in the same lane or capillary, and each signal is reported as the target signal divided by the corresponding GAPDH signal; where a lysate was loaded in more than one capillary with different primary antibodies, each target was normalised to the GAPDH of its own capillary. Phosphorylated/total ratios are per-animal ratios of the two normalised values.

#### Western blotting (WB)

Conventional immunoblotting was performed using brain lysates prepared in 5% SDS. Lysates were resolved on 10% SDS-PAGE gels and transferred to polyvinylidene difluoride (PVDF) membranes (Bio-Rad). After blocking for 1 h at room temperature in 5% skim milk, membranes were incubated with primary antibodies at 4 °C overnight. To measure GSK-3 expression, membranes were probed with primary antibodies against total GSK-3α/β (mouse, Cat# MA3-038, Thermo Fisher Scientific, 1:5000), p-GSK-3α/β (Ser21/9) (rabbit, Cat# 8566, Cell Signaling, 1:1000), or p-GSK-3α/β (Tyr279/216) (rabbit, Cat# ab68476, Abcam, 1:2000). Phosphorylated GSK-3 signals were normalised to total GSK-3 to calculate the phosphorylation ratio. The loading control was probed with a rabbit GAPDH antibody (Cat# 2118, Cell Signaling, 1:5000). Membranes were subsequently incubated with horseradish peroxidase (HRP)-conjugated goat anti-mouse (Cat# P044701-2, Dako, 1:2000) or swine anti-rabbit (Cat# P021702-2, Dako, 1:2000) secondary antibody, and bands were developed using enhanced chemiluminescence (ECL) reagent A (2.5 mM luminol, 2 mM 4-iodophenylboronic acid (4-IPBA), 10 mM Tris-HCl) and reagent B (0.03% hydrogen peroxide, 10 mM Tris-HCl). Immunoreactive bands were imaged on a ChemiDoc Imaging System (Bio-Rad) and quantified with Image Lab software (Bio-Rad).

#### Microfluidic immunoblotting (WES)

Automated western blotting was performed using the Simple Western system (ProteinSimple) and lysates prepared as described above, following the manufacturer’s instructions. Total GSK-3α/β (mouse, Cat# MA3-038, Thermo Fisher Scientific, 1:320) and p-GSK-3α/β (Tyr279/216) (rabbit, Cat# ab68476, Abcam, 1:320) were measured, and Tyr-phosphorylated/total GSK-3 ratios were calculated. Total Akt was detected with rabbit Akt antibody (Cat# 9272, Cell Signaling, 1:320). Activation-associated p-Akt (Thr308) was detected with rabbit p-Akt antibody (Cat# 9275, Cell Signaling, 1:80). To measure tau expression, mouse Tau-5 antibody (Cat# MAB361, Sigma-Aldrich, 1:500), rabbit p-tau (Ser396) antibody (Cat# ab109390, Abcam, 1:160) and mouse p-tau (Thr181) antibody AT270 (Cat# MN1050, Thermo Fisher Scientific, 1:20) were used.^41^ Rabbit GAPDH antibody (Cat# 2118, Cell Signaling, 1:5000) was used as a loading control. Anti-mouse (Cat# DM-002, ProteinSimple) and anti-rabbit (Cat# DM-001, ProteinSimple) detection modules were used to detect primary antibody binding. Data were collected and analysed using Compass software (ProteinSimple). Electropherograms were visualised as pseudo-blots (Fig. 2B), and protein abundance was calculated from the area under each chemiluminescence peak (Fig. 2C).

**Figure 2.**
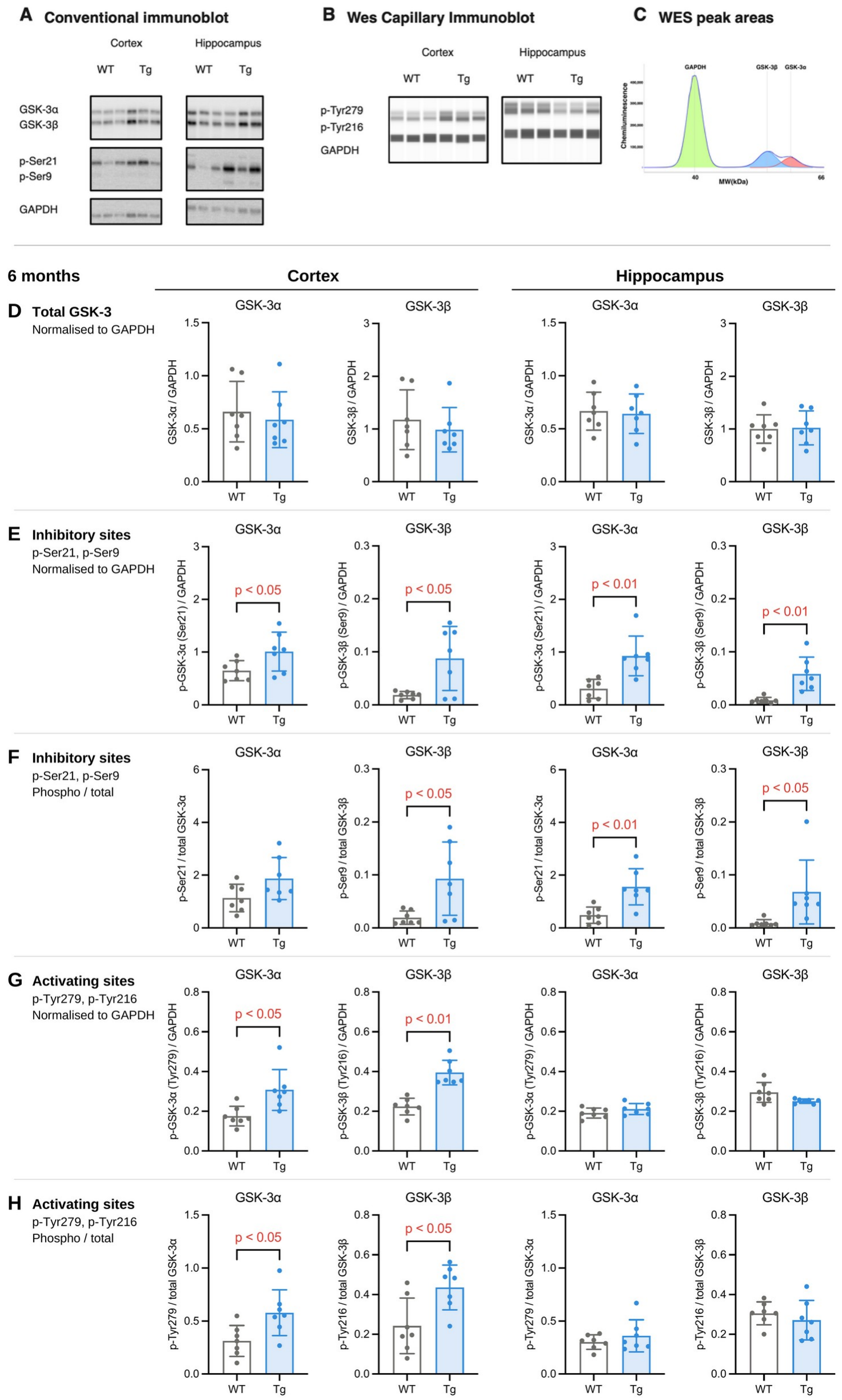
GSK-3 expression and regulatory phosphorylation in 6-month-old Tg2576 mice. (A) Representative conventional immunoblots of total GSK-3 and Ser21- and Ser9-phosphorylated GSK-3. (B) Representative WES pseudo-blots of Tyr279- and Tyr216-phosphorylated GSK-3. (C) Representative WES chemiluminescence peaks used for area-under-the-curve quantification. (D) Total GSK-3α and GSK-3β do not differ between genotypes in cortex or hippocampus. (E) Inhibitory p-GSK-3α (Ser21) and p-GSK-3β (Ser9) are higher in Tg2576 mice in both regions. (F) The corresponding phosphorylated/total ratios. (G) Activation-associated p-GSK-3α (Tyr279) and p-GSK-3β (Tyr216) are higher in Tg2576 cortex and unchanged in hippocampus. (H) The corresponding phosphorylated/total ratios. n = 7 per genotype for every panel. Signals are normalised to GAPDH; ratios use the matching total GSK-3. Bars show mean ± SD with individual animals; WT grey, Tg2576 blue. p-values are from Welch’s t-test. Uncropped images are shown in Supplemental Figure 3.

### Statistical analysis

All analyses were conducted using GraphPad Prism 11. Genotype comparisons within each age and region used Welch’s unequal-variance t-test; the exact two-sided Mann–Whitney U test is reported alongside in Supplemental Table 1. Effect sizes are Hedges’ g with 95% confidence intervals.^42^ Region and site specificity were tested by two-way mixed-design ANOVA on log-transformed values, with genotype as the between-animal factor and region (cortex, hippocampus) or phosphorylation site (Ser, Tyr) as the within-animal factor; the genotype × region or genotype × site interaction is reported. Correlations between phosphorylation sites were assessed by Spearman’s correlation across all animals. Bar charts show individual animals with the group mean ± standard deviation.

## Results

### Cortical GSK-3 is phosphorylated at both regulatory sites, hippocampal GSK-3 at the inhibitory sites only, in 6-month-old Tg2576 mice

Total GSK-3α and GSK-3β did not differ significantly between 6-month-old Tg2576 and WT mice in either cortex or hippocampus (Fig. 2A, D). Despite similar total levels, inhibitory serine phosphorylation was higher in Tg2576 mice in both regions: p-GSK-3α (Ser21) 1.6-fold in cortex (p < 0.05) and 3.1-fold in hippocampus (p < 0.01), and p-GSK-3β (Ser9) 4.8-fold in cortex (p < 0.05) and 6.7-fold in hippocampus (p < 0.01) (Fig. 2E). The phosphorylated/total ratios provided similar trends (Fig. 2F; cortical p-GSK-3α (Ser21)/GSK-3α, p = 0.07; all others, p < 0.05).

Cortex and hippocampus exhibited different levels of activation-associated tyrosine phosphorylation. In cortex, p-GSK-3α (Tyr279) and p-GSK-3β (Tyr216) were both 1.8-fold higher in Tg2576 mice (p < 0.05 and p < 0.01, respectively; Fig. 2B, G), with similarly elevated Tyr-phosphorylated/total ratios (Fig. 2H; p < 0.05 for both). In hippocampus, neither tyrosine site was significantly increased. Here, Tyr216 was lower (0.85-fold, p = 0.06) compared to WT, whereas the ratios were unchanged.

The 6-month phosphorylation profile therefore differed between regions. In cortex, phosphorylation increased at both the activating tyrosine and the inhibitory serine sites without a change in total GSK-3; in hippocampus, phosphorylation increased only at the inhibitory sites.

### The tyrosine response is cortex-specific, and in cortex the two sites are correlated across animals

To test whether the GSK-3 phosphorylation response differed between regions and whether the two regulatory sites changed together, interaction and correlation tests were performed. Because the same mouse supplied both regions, we tested region specificity directly as the genotype × region interaction of a two-way mixed ANOVA (Fig. 3A–D). For both isoforms, the activating tyrosine site showed a significant interaction: Tg2576 mice were above their WT littermates in cortex but at or below them in hippocampus (p-GSK-3β Tyr216, F(1,12) = 43.6, p < 0.01, Fig. 3A; p-GSK-3α Tyr279, F(1,12) = 6.8, p < 0.05, Fig. 3C). The inhibitory serine sites rose in both regions. For p-GSK-3β (Ser9) the increase was similar in cortex and hippocampus (interaction F(1,12) = 2.8, p = 0.12, Fig. 3B). For p-GSK-3α (Ser21), the increase was larger in hippocampus (interaction F(1,12) = 5.8, p < 0.05, Fig. 3D). Within hippocampus, the inhibitory and activating sites moved in opposite directions (genotype × site interaction F(1,12) = 54.2 for GSK-3β and 13.1 for GSK-3α, both p < 0.01), whereas in cortex they moved in the same direction (F(1,12) = 2.0, p = 0.18 for GSK-3β; F(1,12) = 0.5, p = 0.48 for GSK-3α).

**Figure 3.**
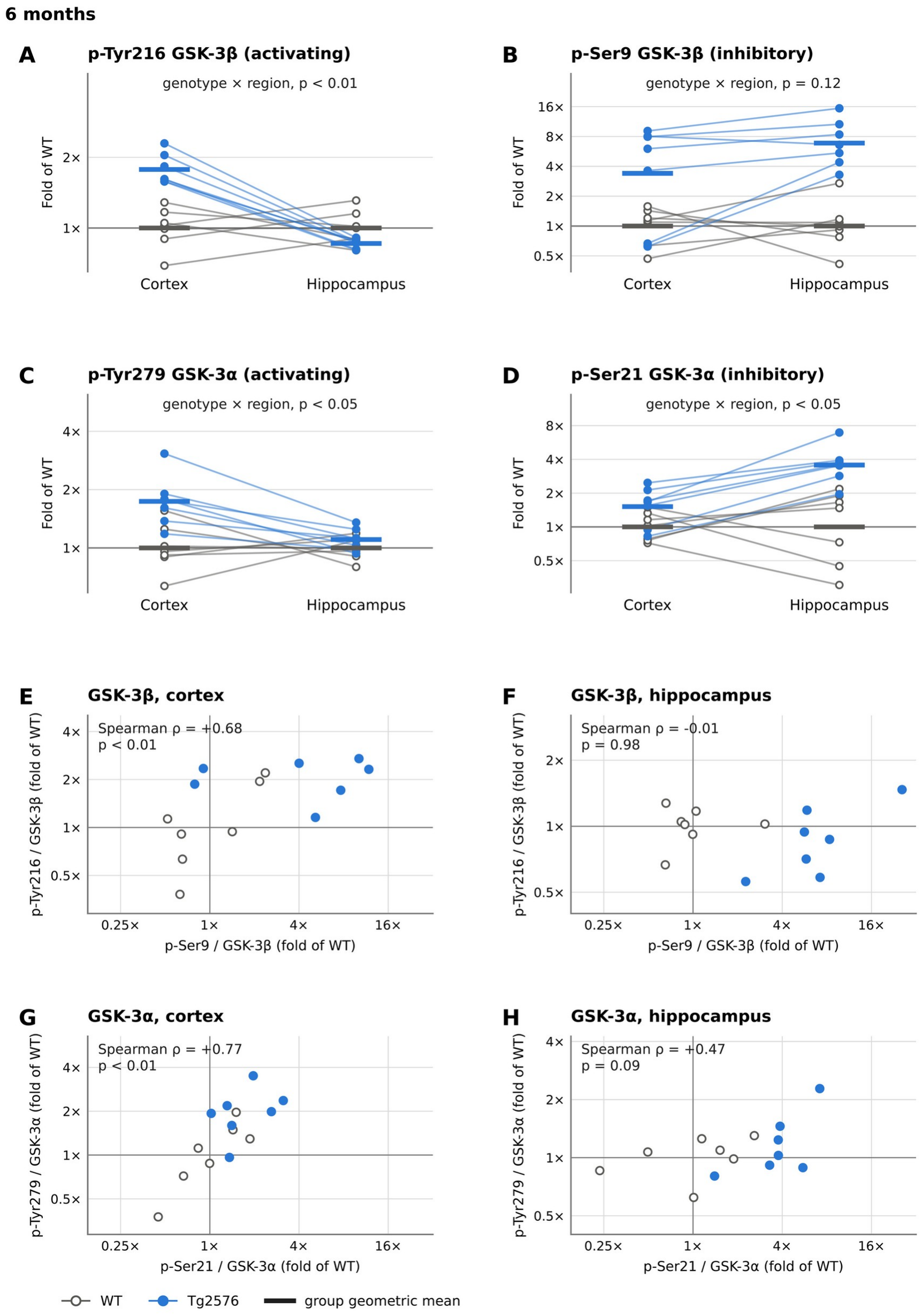
Region and site specificity of the GSK-3 response at 6 months. (A–D) Per-animal values of p-GSK-3β (Tyr216) (A), p-GSK-3β (Ser9) (B), p-GSK-3α (Tyr279) (C) and p-GSK-3α (Ser21) (D) in cortex and hippocampus, each expressed as fold change relative to the WT geometric mean of that region on a log scale. Lines join the two regions of the same mouse, with bars marking the group geometric mean. The genotype × region interaction is calculated with a two-way mixed ANOVA on log values to investigate fold change, with genotype between animals and region within animals. (E–H) Per-animal serine against tyrosine phosphorylation ratios, as fold change of the WT geometric mean: Ser9/GSK-3β against Tyr216/GSK-3β in cortex (E) and hippocampus (F), and Ser21/GSK-3α against Tyr279/GSK-3α in cortex (G) and hippocampus (H), with Spearman correlation across all 14 mice. n = 7 per genotype; WT grey, Tg2576 blue.

Correlation tests showed the same regional differences (Fig. 3E–H). In cortex, the p-GSK-3β (Ser9)/total GSK-3β (abbreviated as Ser9/GSK-3β; the same notation is used for the following ratios) and Tyr216/GSK-3β ratios were correlated across all 14 animals (Spearman ρ = 0.68, p < 0.01; Fig. 3E), as did the Ser21/GSK-3α and Tyr279/GSK-3α ratios (ρ = 0.77, p < 0.01; Fig. 3G). In hippocampus, Ser9 phosphorylation in Tg2576 mice was seven times the WT level, but the Ser9 and Tyr216 ratios were not correlated across all animals (ρ = −0.01, p = 0.98; Fig. 3F), and Ser21 and Tyr279 were not significantly correlated either (ρ = 0.47, p = 0.09; Fig. 3H).

### Akt is unchanged at 6 months and tau phosphorylation rises only at Ser396 in hippocampus

We also investigated the proteins Akt (upstream of GSK-3) and tau (downstream). Akt, a major kinase for the inhibitory serine sites, showed no corresponding increase. Total Akt, p-Akt (Thr308) and the p-Akt/total Akt ratio showed no significant differences in either region (Fig. 4A, C, D). Total tau did not differ between genotypes (Fig. 4B). Interestingly, p-tau (Ser396) was 1.6-fold higher in Tg2576 hippocampus (p < 0.05; Fig. 4E), with no significant difference in cortex. The Ser396/total tau ratio did not differ in either region (Fig. 4F). The level of p-tau (Thr181, AT270) and its ratio to total tau were unchanged in both regions (Fig. 4G, H).

**Figure 4.**
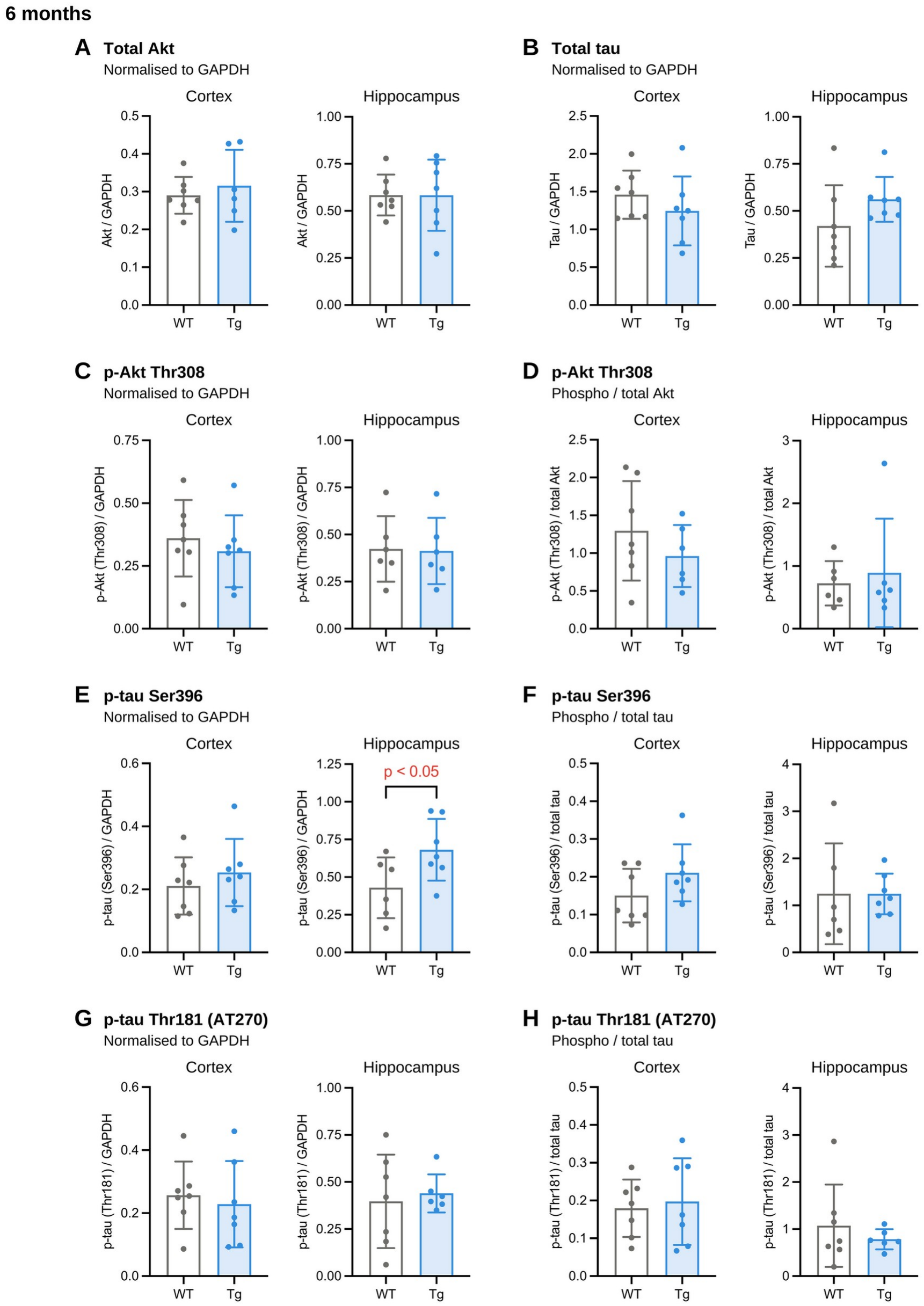
Akt and tau in 6-month-old Tg2576 mice. (A) Total Akt. (B) Total tau. (C) p-Akt (Thr308). (D) p-Akt/total Akt. (E) p-tau (Ser396), higher in Tg2576 hippocampus (p < 0.05). (F) p-tau (Ser396)/total tau. (G) p-tau (Thr181, AT270). (H) p-tau (Thr181)/total tau. n = 6–7 per genotype. Signals are normalised to GAPDH. Bars show mean ± SD with individual animals; WT grey, Tg2576 blue. p-values are from Welch’s t-test.

### Cortical tyrosine phosphorylation persists at 12 months with unchanged total GSK-3

All GSK-3 targets were measured again in a 12-month-old cohort using the WES system. Total GSK-3α and GSK-3β were at similar levels between genotypes in cortex (Fig. 5A). Cortical p-GSK-3α (Tyr279) was 1.4-fold higher in Tg2576 mice (p < 0.05), and mean p-GSK-3β (Tyr216) was 1.6-fold higher (p = 0.07; Fig. 5D). Similar effects in the phosphorylated/total ratios were seen (Fig. 5E; p < 0.05). Genotype differences in inhibitory Ser21 and Ser9 phosphorylation did not reach significance, although the means were 1.4- and 2.2-fold higher, respectively, with wide variation (Fig. 5B, C). In hippocampus, tyrosine phosphorylation was not increased, with total GSK-3 and the ratios unchanged (Fig. 5F; Supplemental Figure 2).

**Figure 5.**
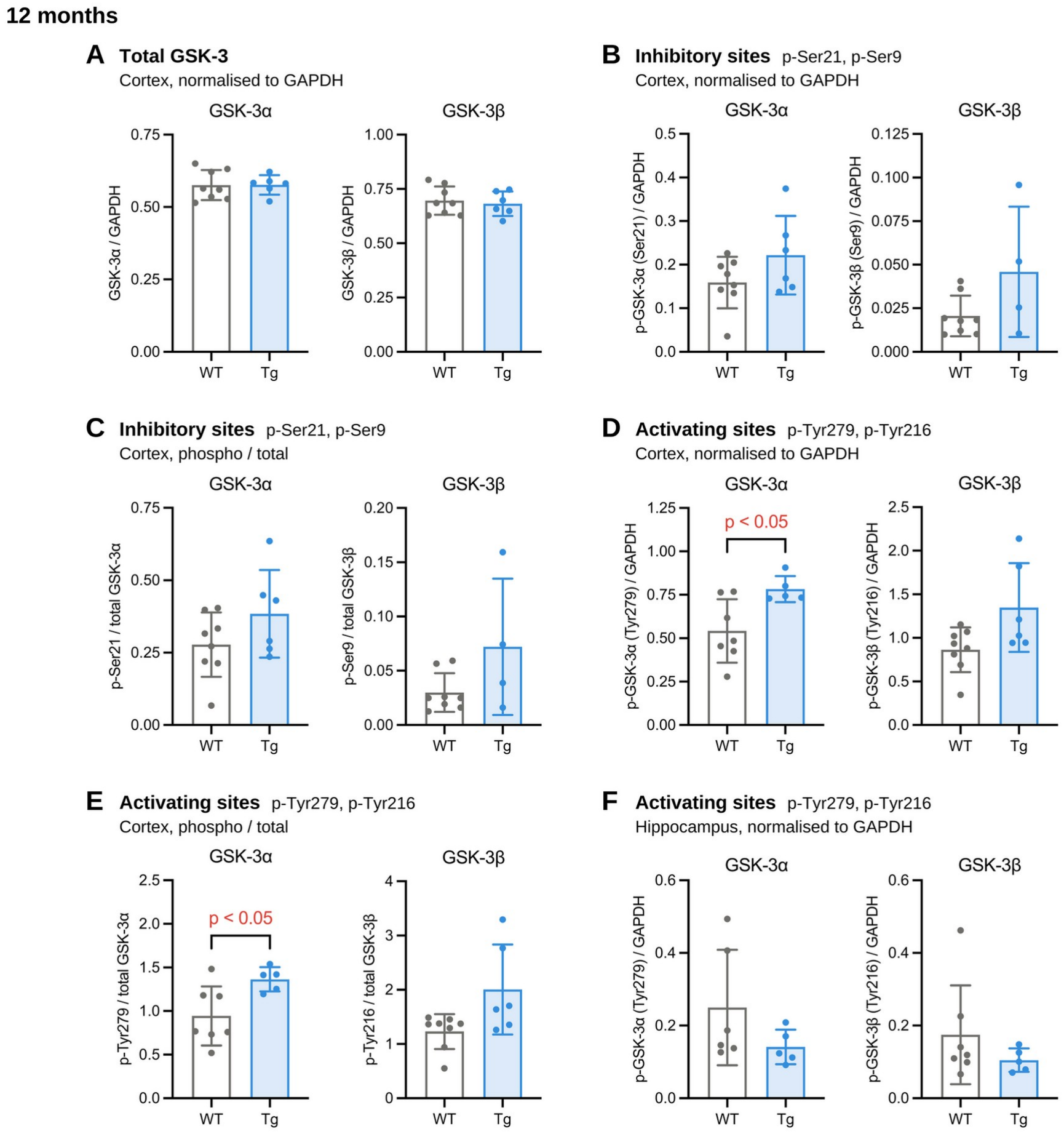
GSK-3 expression and regulatory phosphorylation in 12-month-old Tg2576 mice. (A) Cortical total GSK-3α and GSK-3β. (B) Cortical p-GSK-3α (Ser21) and p-GSK-3β (Ser9). (C) The corresponding phosphorylated/total ratios. (D) Cortical p-GSK-3α (Tyr279) and p-GSK-3β (Tyr216), with higher mean levels in Tg2576 mice (p < 0.05 for Tyr279). (E) The corresponding phosphorylated/total ratios. (F) Hippocampal p-GSK-3α (Tyr279) and p-GSK-3β (Tyr216), not increased. Cortex: n = 7–8 WT and 4–6 Tg2576; hippocampus: n = 6–7 WT and 5 Tg2576. Signals are normalised to GAPDH in the same capillary; ratios use the matching total GSK-3. Bars show mean ± SD with individual animals; WT grey, Tg2576 blue. p-values are from Welch’s t-test.

Akt and tau were also examined in cortex (Fig. 6). Total Akt, p-Akt (Thr308) and their ratio did not differ between genotypes, nor did total tau, p-tau (Ser396) or the Ser396/total tau ratio. The p-tau (Thr181) level in Tg2576 mice was 0.76 times the WT level (p = 0.07). The corresponding Thr181/total tau ratio was lower in Tg2576 mice (p < 0.05; Fig. 6H). Hippocampal total Akt did not differ (p = 0.12; Supplemental Figure 2). Within the same WES runs, Tg2576 cortex at 12 months carried 1.9-fold more p-GSK-3β (Tyr216) and 2.8-fold more p-tau (Ser396) than at 6 months (p < 0.05 and p < 0.01, respectively; Supplemental Figure 1).

**Figure 6.**
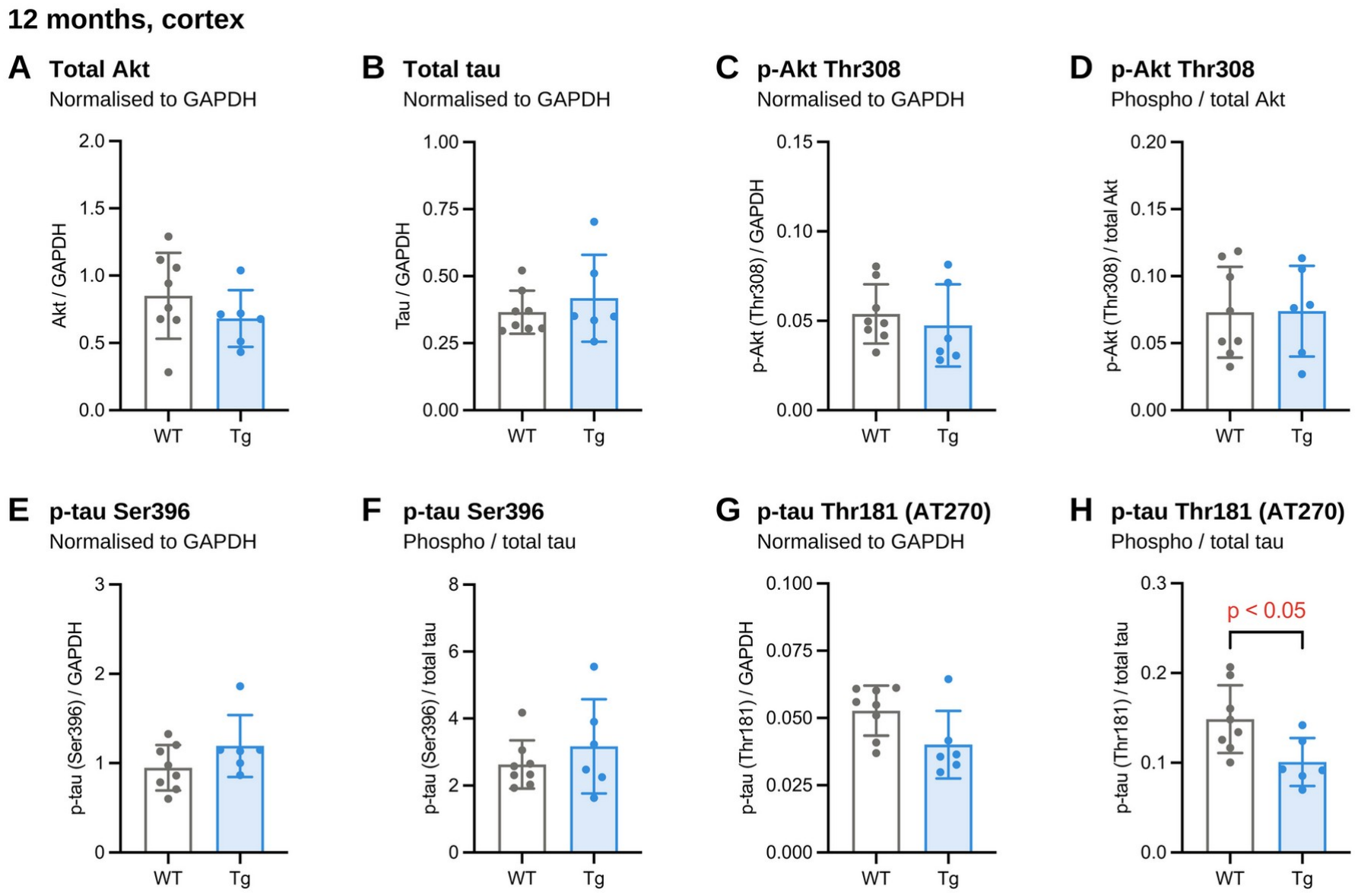
Akt and tau in the cortex of 12-month-old Tg2576 mice. (A) Total Akt. (B) Total tau. (C) p-Akt (Thr308). (D) p-Akt/total Akt. (E) p-tau (Ser396). (F) p-tau (Ser396)/total tau. (G) p-tau (Thr181, AT270). (H) p-tau (Thr181)/total tau, lower in Tg2576 mice (p < 0.05, unadjusted). n = 8 WT and 6 Tg2576. Signals are normalised to GAPDH in the same capillary. Bars show mean ± SD with individual animals; WT grey, Tg2576 blue. p-values are from Welch’s t-test.

## Discussion

In our study, we found that AβPP overexpression in Tg2576 mice changed the regulatory state of GSK-3, with different patterns in the two regions that we studied: cortex and hippocampus. In cortex at 6 months, phosphorylation rose at both the activating tyrosine sites and the inhibitory serine sites consistently within animals, while the amount of total GSK-3 stayed constant. The tyrosine increase was still present at 12 months in cortex, whereas the serine increase was no longer significant. In hippocampus, only inhibitory serine phosphorylation rose, whereas the activating sites were not altered. Upstream, the Akt measures showed no increase, whereas downstream, hippocampal p-tau (Ser396) was higher at 6 months despite the absence of any activating change in GSK-3 there. Therefore, we did not find consistent evidence supporting uniform GSK-3 activation proposed by the GSK-3 hypothesis of AD.^4^

The cortical pattern, with more phosphorylation at both the activating and the inhibitory sites, is not the simple inhibition that serine phosphorylation alone would indicate. Two features of GSK-3 biology reported by previous studies make the cortical pattern understandable. As described in the Introduction, Tyr279 and Tyr216 phosphorylation is an autophosphorylation event that occurs as the kinase stabilises (Fig. 1A),^13,14^ so a higher Tyr-phosphorylated proportion with an unchanged total GSK-3 level indicates a larger proportion of the enzyme in its autophosphorylated, active form, instead of activation by an upstream kinase. Ser21 and Ser9 phosphorylation, however, inhibits GSK-3 by occupying the pocket that binds primed substrates.^12^ There is a lack of evidence that phosphorylation of one site removes the phosphorylation of the other site. Even if there is such a mechanism, the time between one phosphorylation event and a dephosphorylation event is unknown. A cortical GSK-3 pool in which both regulatory phosphorylation inputs rise together could therefore contain a larger self-activated proportion and, at the same time, be more restrained towards substrates, including tau Ser396 (Fig. 1B). That the two phosphorylation forms rose in the same animals argues for one upstream driver acting on GSK-3 activation and its inhibitory input at once, rather than two unrelated changes. The same combination is seen in human AD cortex, where active Tyr216-phosphorylated GSK-3β accumulates in neurons before tau tangling^30^ while Ser9 phosphorylation and Akt activation also rise.^31,32^ The cortical profile of Tg2576 mice in our study therefore reproduces a feature of the human phenotype.

The pattern of results from hippocampus is simpler. Phosphorylation of inhibitory sites rose three- to seven-fold with no change at the activating sites, a pattern expected to inhibit hippocampal GSK-3.^12^ This is the opposite of the loss of Ser9 phosphorylation reported in the hippocampus of 5XFAD mice,^28^ which carry five familial AD mutations in AβPP and presenilin 1 and a far higher Aβ load, so the direction of the serine response may depend on the model and its Aβ burden rather than on mutated AβPP overexpression. The genotype × region interaction was significant for the tyrosine site of both isoforms (p < 0.01 for GSK-3β, p < 0.05 for GSK-3α), so the regional difference might lie in the tyrosine response. Additionally, the serine response was present in both regions and was larger in hippocampus for GSK-3α. Therefore, the hippocampal rise in p-tau (Ser396) occurred without any increase in activating GSK-3 phosphorylation. Other kinases or reduced phosphatase activity could be the alternative explanations: PP2A dephosphorylates tau and also regulates GSK-3 and CDK5,^43–45^ and the phosphorylation of tau at Ser396 is shared among several kinases.^46^ Plaque-associated tau phosphorylation in Tg2576 brain has been described before.^47^ Activated Tyr216-phosphorylated GSK-3β does accumulate in human AD neurons before the formation of tangles.^48^ GSK-3β phosphorylation of tau is also sufficient to drive filament assembly *in vitro*.^49^ However, pathogenic capacity does not equate to activation in every region at every stage. The failure of the GSK-3 inhibitor tideglusib in a 26-week phase II trial^25^ shows that the stage and pathophysiological context in patients for GSK-3 inhibition remain unclear. Three factors may explain why the two regions differed and why hippocampal tau Ser396 phosphorylation rose without an activating change in GSK-3.

First, the serine increase was not accompanied by any change in Akt. Akt level, Thr308 phosphorylation and their ratio were unchanged in cortex at both ages and in hippocampus at 6 months, and p-Akt did not follow Ser9 across animals. Soluble Aβ has been reported to blunt insulin receptor signalling to Akt,^22^ which predicts less serine phosphorylation, so the increase might come from another input. Ser21 and Ser9 are phosphorylated by several other kinases, including p70 S6 kinase, MAPKAP kinase-1, PKA and PKC,^10,50,51^ and their phosphorylation could be altered by PP2A as well.^43,52^ Any of these inputs could account for the serine increase. As we did not measure them in this study, they are the next targets for investigation.

Second, whole-tissue lysates average over all cell types and compartments. Oligomeric Aβ concentrates at postsynaptic densities near plaques.^53^ Plaque-associated dystrophic neurites in Tg2576 brain contain phosphorylated tau with GSK-3β implicated locally.^47^ In addition, soluble Aβ activates GSK-3 in experimental systems.^54–56^ Therefore, a plaque-proximal increase in GSK-3 activity could be diluted in homogenised hippocampus and could coexist with the restrained profile we observed. The hippocampus is also where Tg2576 pathology begins: dendritic spine loss and impaired long-term potentiation in the dentate gyrus from 4–5 months,^57^ and memory loss that an anti-Aβ antibody reverses without reducing brain Aβ, implicating soluble Aβ assemblies.^58^ The hippocampal profile at 6 months, serine without tyrosine phosphorylation, can therefore track the earliest Aβ effects rather than plaque load, which is consistent with the cortical tyrosine response being the one that persisted to the plaque-bearing stage. Plaque burden and soluble Aβ were not measured in these animals.

Third, Aβ may not be the only signal derived from the transgenic mutation, and the tau genotype could be important, too. Mice expressing AICD show GSK-3 activation.^26,27^ In bigenic AβPP/tau mice, amyloid aggravates tauopathy through GSK-3β,^59^ with human tau itself acetylating and stabilising GSK-3β.^60^ In our study, Tg2576 mice carry only endogenous mouse tau, so the tau-to-GSK-3 feedback that amplifies activation in bigenic models may be weaker here, which fits a cortical kinase that is more competent but also more restrained rather than simply hyperactive.

This study has limitations. Regulatory phosphorylation is an index of GSK-3 state, not a measurement of catalytic activity. Therefore, an activity assay would provide meaningful information to explain the cortical GSK-3 profile. At 12 months, the serine increase was not significant; the means were 1.4- to 2.2-fold higher with wide variance in a smaller cohort measured by a different method, so these data do not distinguish an attenuated response from loss of power. At 12 months, the hippocampus was characterised for GSK-3 and total Akt only. Tau phosphorylation was assessed at two sites, and Aβ was not measured in the same animals.

In summary, AβPP overexpression in Tg2576 mice produced a region-specific change in the regulatory forms of GSK-3. Cortex showed increased tyrosine and serine phosphorylation at 6 months and a persistent tyrosine increase at 12 months, whereas hippocampus showed increased serine phosphorylation only. Hippocampal tau Ser396 phosphorylation rose without increased activating GSK-3 phosphorylation. In this model, the GSK-3/tau pathway is governed by regional regulation rather than by simple kinase activation, and that is the level at which GSK-3-directed therapy will have to be judged.

## Supporting information

Supplementary Data 1: per-animal dataset

Supplementary Data 2: instrument exports

Supplementary Data 3: analysis scripts

## Acknowledgments

The authors thank members of the laboratory for technical support and scientific discussion. H.D. appreciates the resources provided by Chulabhorn Royal Academy, Thailand, during his doctoral studies.

## Author Contributions

Conceptualization: R.L., P.K., N.C.J. Methodology: R.L., H.D., A.H. Formal analysis: R.L. Investigation: R.L., H.D., A.H. Supervision: P.K., N.C.J. Writing: original draft: R.L. Writing: review and editing: all authors.

## Statements and Declarations

### Ethical Considerations

All animal procedures were approved by the Alfred Research Alliance Animal Ethics Committee (project number E/1869/2018/M) and conducted in accordance with the Australian code for the care and use of animals for scientific purposes. The study is reported in accordance with the ARRIVE guidelines.

### Consent to participate

Not applicable.

### Consent for publication

Not applicable.

### Data Availability

The per-animal dataset, the exclusion log, the instrument export tables for every run, and the analysis and figure scripts are provided as Supplementary Data; raw immunoblot and capillary data files are available from the first author.

