## Supplemental Material (Supplemental Figures 1-3, Supplemental Table 1) for "Activating and inhibitory phosphorylation of glycogen synthase kinase-3 in the Tg2576 mouse model of Alzheimer’s disease"

Contents: Supplemental Figures 1–3; Supplemental Table 1.

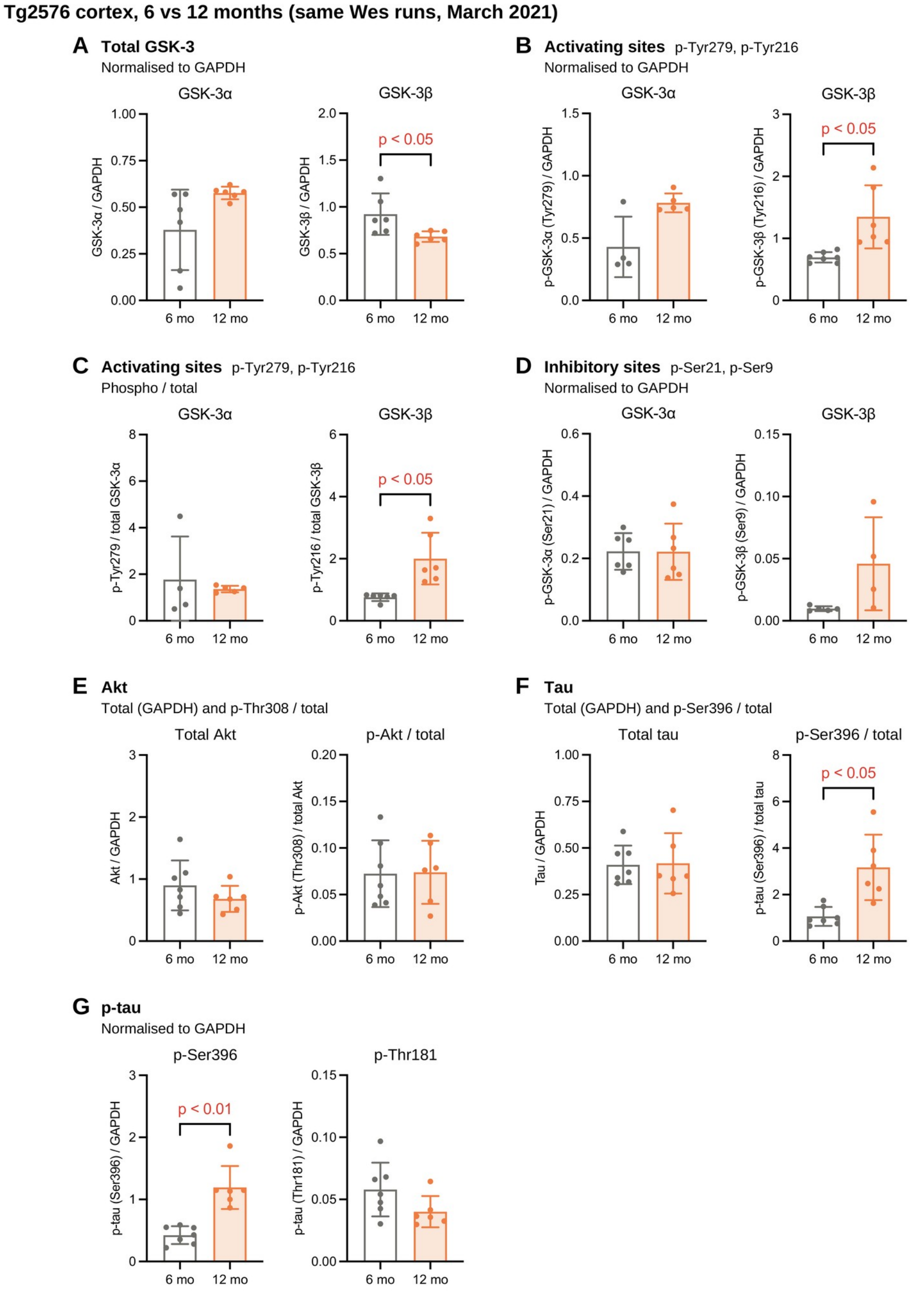


**Supplemental Figure 1.** Tg2576 cortex at 12 months compared with 6 months within the same runs. (A) Total GSK-3α and GSK-3β. (B) p-GSK-3α (Tyr279) and p-GSK-3β (Tyr216). (C) The corresponding phosphorylated/total ratios. (D) p-GSK-3α (Ser21) and p-GSK-3β (Ser9). (E) Total Akt and p-Akt/total Akt. (F) Total tau and p-tau (Ser396)/total tau. (G) p-tau (Ser396) and p-tau (Thr181). n = 6–7 at 6 months and 6 at 12 months (Tyr279: 4 at 6 months and 5 at 12 months; Ser9: 5 at 6 months and 4 at 12 months). Signals are normalised to GAPDH in the same capillary. Bars show mean ± SD; 6 months grey, 12 months orange. p-values are from Welch’s t-test.

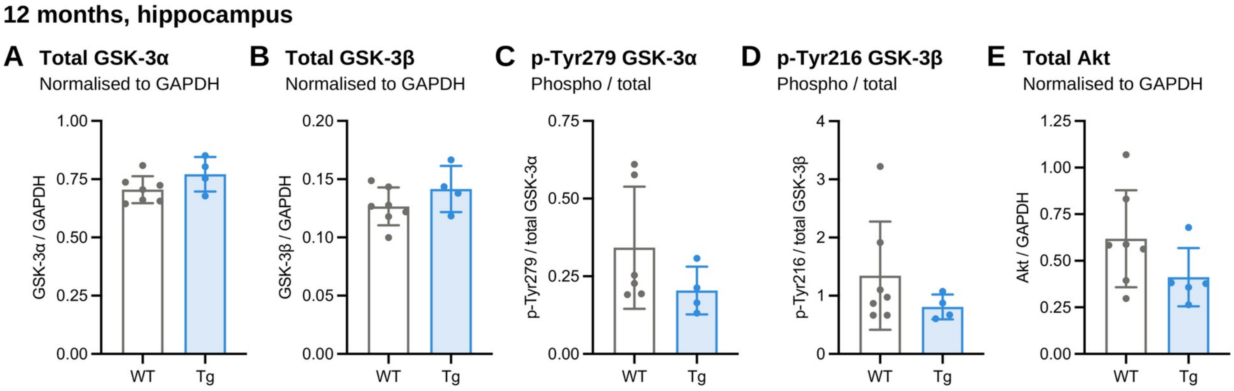



**Supplemental Figure 2.** Hippocampus of 12-month-old Tg2576 mice. (A, B) Total GSK-3α and GSK-3β. (C, D) p-GSK-3α (Tyr279)/GSK-3α and p-GSK-3β (Tyr216)/GSK-3β. (E) Total Akt. n = 7 WT and 5 Tg2576 for total Akt; n = 7 WT and 4 Tg2576 for total GSK-3 and Tyr216/GSK-3β; n = 6 WT and 4 Tg2576 for Tyr279/GSK-3α. Signals are normalised to GAPDH in the same capillary. Bars show mean ± SD; WT grey, Tg2576 blue. p-values are from Welch’s t-test.

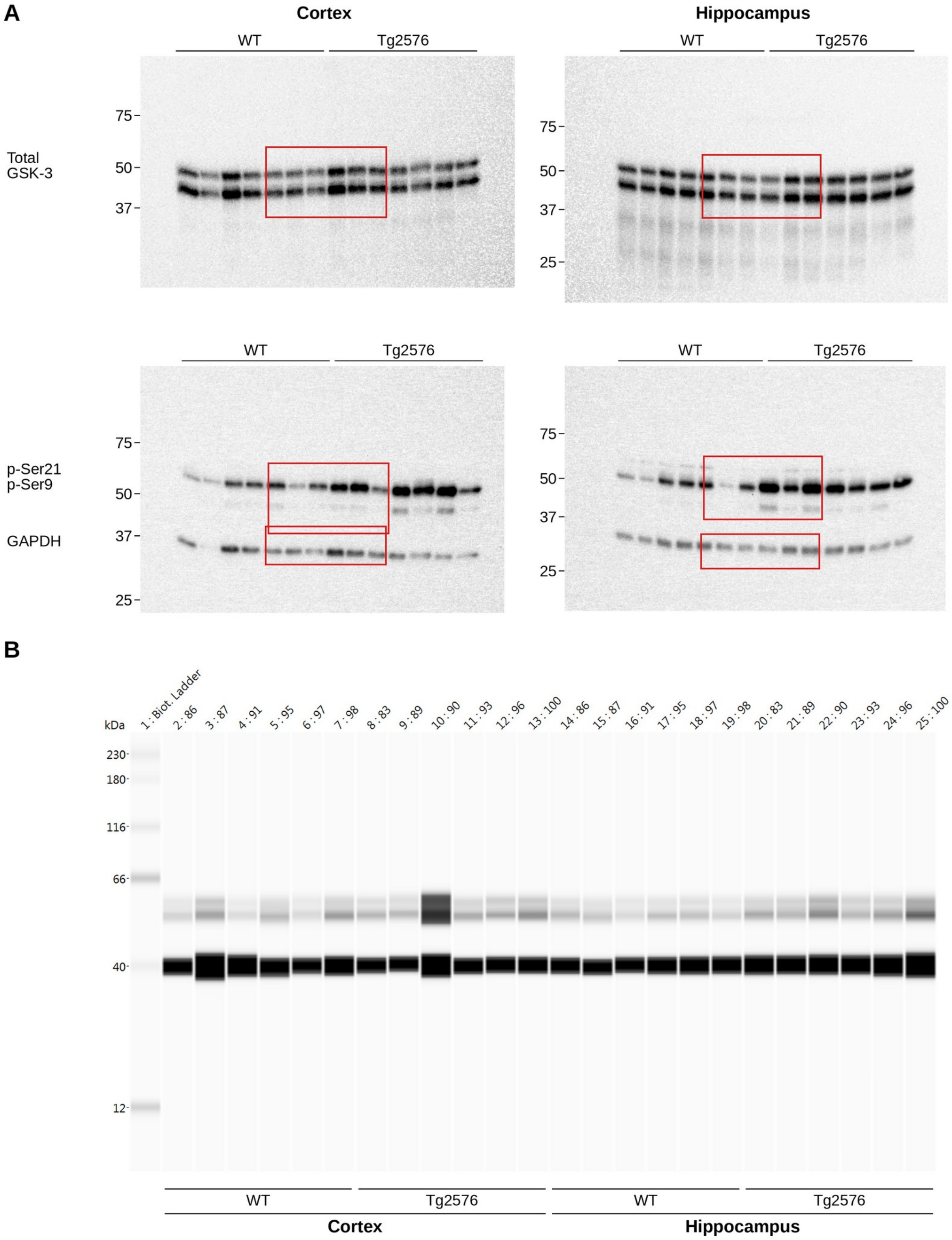


**Supplemental Figure 3.** Uncropped images for Figure 2A and 2B. (A) Whole membranes of the conventional immunoblots: total GSK-3α/β (top) and p-GSK-3α (Ser21)/p-GSK-3β (Ser9) with GAPDH (bottom), each with seven WT and seven Tg2576 samples. Red boxes mark the regions shown in Figure 2A. Molecular weights (kDa) are from the prestained ladder. Each image was adjusted linearly as a whole. (B) Wes lane view of the whole run; lane labels give capillary and animal ID.

**Supplemental Table 1.** Genotype comparisons for every endpoint reported in the main and supplemental figures.

| Age | Region | Measure | n (WT, Tg2576) | WT mean ± SD | Tg2576 mean ± SD | Fold change | Welch p | Mann–Whitney p | Hedges’ g (95% CI) |
|---|---|---|---|---|---|---|---|---|---|
| 6 months | Cortex | Total GSK-3α | 7, 7 | 0.661 ± 0.285 | 0.585 ± 0.264 | 0.89 | 0.62 | 0.71 | -0.26 (-1.31 to 0.79) |
| 6 months | Cortex | Total GSK-3β | 7, 7 | 1.18 ± 0.565 | 0.985 ± 0.422 | 0.84 | 0.49 | 0.54 | -0.36 (-1.42 to 0.70) |
| 6 months | Cortex | p-GSK-3α (Ser21) | 7, 7 | 0.648 ± 0.19 | 1.01 ± 0.369 | 1.56 | < 0.05 | < 0.05 | 1.16 (0.02 to 2.29) |
| 6 months | Cortex | p-GSK-3β (Ser9) | 7, 7 | 0.0184 ± 0.00682 | 0.0876 ± 0.0604 | 4.77 | < 0.05 | 0.10 | 1.51 (0.32 to 2.70) |
| 6 months | Cortex | Ser21/GSK-3α | 7, 7 | 1.14 ± 0.522 | 1.87 ± 0.798 | 1.65 | 0.07 | 0.13 | 1.02 (-0.09 to 2.14) |
| 6 months | Cortex | Ser9/GSK-3β | 7, 7 | 0.0193 ± 0.0127 | 0.0929 ± 0.0693 | 4.82 | < 0.05 | < 0.05 | 1.39 (0.22 to 2.55) |
| 6 months | Cortex | p-GSK-3α (Tyr279) | 7, 7 | 0.175 ± 0.0498 | 0.307 ± 0.103 | 1.75 | < 0.05 | < 0.01 | 1.52 (0.33 to 2.71) |
| 6 months | Cortex | p-GSK-3β (Tyr216) | 7, 7 | 0.224 ± 0.0418 | 0.395 ± 0.0618 | 1.76 | < 0.01 | < 0.01 | 3.03 (1.50 to 4.57) |
| 6 months | Cortex | Tyr279/GSK-3α | 7, 7 | 0.312 ± 0.146 | 0.578 ± 0.216 | 1.85 | < 0.05 | < 0.05 | 1.35 (0.19 to 2.51) |
| 6 months | Cortex | Tyr216/GSK-3β | 7, 7 | 0.242 ± 0.14 | 0.436 ± 0.113 | 1.80 | < 0.05 | < 0.05 | 1.43 (0.25 to 2.60) |
| 6 months | Cortex | Total Akt | 7, 6 | 0.29 ± 0.0486 | 0.316 ± 0.0952 | 1.09 | 0.57 | 0.73 | 0.32 (-0.78 to 1.42) |
| 6 months | Cortex | p-Akt (Thr308) | 7, 7 | 0.36 ± 0.153 | 0.308 ± 0.143 | 0.86 | 0.52 | 0.46 | -0.33 (-1.38 to 0.73) |
| 6 months | Cortex | p-Akt/total Akt | 7, 6 | 1.29 ± 0.658 | 0.961 ± 0.41 | 0.74 | 0.29 | 0.37 | -0.56 (-1.67 to 0.56) |
| 6 months | Cortex | Total tau | 7, 7 | 1.46 ± 0.319 | 1.25 ± 0.456 | 0.85 | 0.33 | 0.38 | -0.51 (-1.57 to 0.55) |
| 6 months | Cortex | p-tau (Ser396) | 7, 7 | 0.211 ± 0.0909 | 0.254 ± 0.107 | 1.20 | 0.44 | 0.32 | 0.40 (-0.66 to 1.46) |
| 6 months | Cortex | p-tau (Ser396)/total tau | 7, 7 | 0.15 ± 0.0709 | 0.211 ± 0.0754 | 1.40 | 0.15 | 0.21 | 0.77 (-0.31 to 1.86) |
| 6 months | Cortex | p-tau (Thr181, AT270) | 7, 7 | 0.257 ± 0.107 | 0.228 ± 0.137 | 0.89 | 0.67 | 0.54 | -0.22 (-1.27 to 0.83) |
| 6 months | Cortex | p-tau (Thr181)/total tau | 7, 7 | 0.179 ± 0.0761 | 0.197 ± 0.115 | 1.10 | 0.74 | 0.90 | 0.17 (-0.88 to 1.22) |
| 6 months | Hippocampus | Total GSK-3α | 7, 7 | 0.666 ± 0.179 | 0.642 ± 0.186 | 0.96 | 0.81 | 0.80 | -0.12 (-1.17 to 0.93) |
| 6 months | Hippocampus | Total GSK-3β | 7, 7 | 1 ± 0.27 | 1.02 ± 0.32 | 1.02 | 0.90 | 1.00 | 0.07 (-0.98 to 1.11) |
| 6 months | Hippocampus | p-GSK-3α (Ser21) | 7, 7 | 0.303 ± 0.181 | 0.927 ± 0.377 | 3.06 | < 0.01 | < 0.01 | 1.97 (0.70 to 3.25) |
| 6 months | Hippocampus | p-GSK-3β (Ser9) | 7, 7 | 0.0087 ± 0.0055 | 0.0585 ± 0.0316 | 6.72 | < 0.01 | < 0.01 | 2.05 (0.76 to 3.35) |
| 6 months | Hippocampus | Ser21/GSK-3α | 7, 7 | 0.48 ± 0.307 | 1.55 ± 0.685 | 3.24 | < 0.01 | < 0.01 | 1.90 (0.64 to 3.16) |
| 6 months | Hippocampus | Ser9/GSK-3β | 7, 7 | 0.00904 ± 0.00663 | 0.0678 ± 0.0604 | 7.50 | < 0.05 | < 0.01 | 1.28 (0.13 to 2.43) |
| 6 months | Hippocampus | p-GSK-3α | 7, 7 | 0.191 ± 0.0253 | 0.211 ± 0.028 | 1.10 | 0.19 | 0.21 | 0.70 (-0.38 to |

| Age | Region | Measure | n (WT, Tg2576) | WT mean ± SD | Tg2576 mean ± SD | Fold change | Welch p | Mann–Whitney p | Hedges’ g (95% CI) |
|---|---|---|---|---|---|---|---|---|---|
| | | (Tyr279) | | | | | | | 1.77) |
| 6 months | Hippocampus | p-GSK-3β (Tyr216) | 7, 7 | 0.295 ± 0.05 | 0.251 ± 0.0113 | 0.85 | 0.06 | 0.05 | -1.14 (-2.27 to -0.01) |
| 6 months | Hippocampus | Tyr279/GSK-3α | 7, 7 | 0.301 ± 0.0685 | 0.361 ± 0.151 | 1.20 | 0.37 | 0.80 | 0.48 (-0.59 to 1.54) |
| 6 months | Hippocampus | Tyr216/GSK-3β | 7, 7 | 0.305 ± 0.0579 | 0.271 ± 0.0993 | 0.89 | 0.45 | 0.38 | -0.40 (-1.46 to 0.66) |
| 6 months | Hippocampus | Total Akt | 7, 7 | 0.584 ± 0.109 | 0.583 ± 0.189 | 1.00 | 0.99 | 1.00 | -0.01 (-1.05 to 1.04) |
| 6 months | Hippocampus | p-Akt (Thr308) | 6, 6 | 0.424 ± 0.174 | 0.413 ± 0.175 | 0.97 | 0.92 | 0.82 | -0.06 (-1.19 to 1.07) |
| 6 months | Hippocampus | p-Akt/total Akt | 6, 6 | 0.725 ± 0.355 | 0.891 ± 0.866 | 1.23 | 0.68 | 0.82 | 0.23 (-0.90 to 1.37) |
| 6 months | Hippocampus | Total tau | 7, 7 | 0.42 ± 0.216 | 0.561 ± 0.119 | 1.34 | 0.16 | 0.10 | 0.76 (-0.33 to 1.84) |
| 6 months | Hippocampus | p-tau (Ser396) | 6, 7 | 0.429 ± 0.202 | 0.681 ± 0.204 | 1.59 | < 0.05 | 0.05 | 1.15 (-0.03 to 2.33) |
| 6 months | Hippocampus | p-tau (Ser396)/total tau | 6, 7 | 1.25 ± 1.07 | 1.24 ± 0.432 | 1.00 | 0.99 | 0.45 | -0.00 (-1.09 to 1.09) |
| 6 months | Hippocampus | p-tau (Thr181, AT270) | 7, 6 | 0.397 ± 0.248 | 0.439 ± 0.101 | 1.11 | 0.69 | 0.84 | 0.20 (-0.89 to 1.29) |
| 6 months | Hippocampus | p-tau (Thr181)/total tau | 7, 6 | 1.07 ± 0.877 | 0.783 ± 0.215 | 0.73 | 0.43 | 0.84 | -0.40 (-1.50 to 0.70) |
| 12 months | Cortex | Total GSK-3α | 8, 6 | 0.576 ± 0.0518 | 0.577 ± 0.0336 | 1.00 | 0.98 | 0.85 | 0.01 (-1.04 to 1.07) |
| 12 months | Cortex | Total GSK-3β | 8, 6 | 0.696 ± 0.0654 | 0.682 ± 0.0563 | 0.98 | 0.67 | 0.95 | -0.22 (-1.28 to 0.85) |
| 12 months | Cortex | p-GSK-3α (Ser21) | 8, 6 | 0.159 ± 0.0592 | 0.222 ± 0.0903 | 1.39 | 0.18 | 0.28 | 0.79 (-0.30 to 1.89) |
| 12 months | Cortex | p-GSK-3β (Ser9) | 8, 4 | 0.0205 ± 0.0117 | 0.0459 ± 0.0374 | 2.23 | 0.27 | 0.21 | 1.03 (-0.24 to 2.30) |
| 12 months | Cortex | Ser21/GSK-3α | 8, 6 | 0.278 ± 0.111 | 0.384 ± 0.151 | 1.38 | 0.18 | 0.23 | 0.77 (-0.33 to 1.86) |
| 12 months | Cortex | Ser9/GSK-3β | 8, 4 | 0.0299 ± 0.0179 | 0.0721 ± 0.0628 | 2.41 | 0.27 | 0.28 | 1.04 (-0.23 to 2.31) |
| 12 months | Cortex | p-GSK-3α (Tyr279) | 7, 5 | 0.542 ± 0.182 | 0.783 ± 0.0752 | 1.45 | < 0.05 | 0.07 | 1.49 (0.20 to 2.79) |
| 12 months | Cortex | p-GSK-3β (Tyr216) | 8, 6 | 0.864 ± 0.255 | 1.35 ± 0.51 | 1.56 | 0.07 | < 0.05 | 1.19 (0.04 to 2.33) |
| 12 months | Cortex | Tyr279/GSK-3α | 7, 5 | 0.945 ± 0.338 | 1.36 ± 0.139 | 1.44 | < 0.05 | < 0.05 | 1.40 (0.12 to 2.68) |
| 12 months | Cortex | Tyr216/GSK-3β | 8, 6 | 1.23 ± 0.322 | 2 ± 0.831 | 1.63 | 0.07 | 0.11 | 1.23 (0.08 to 2.38) |
| 12 months | Cortex | Total Akt | 8, 6 | 0.85 ± 0.319 | 0.682 ± 0.21 | 0.80 | 0.26 | 0.28 | -0.56 (-1.64 to 0.51) |
| 12 months | Cortex | p-Akt (Thr308) | 8, 6 | 0.0539 ± 0.0166 | 0.0474 ± 0.023 | 0.88 | 0.58 | 0.34 | -0.31 (-1.37 to 0.76) |
| 12 months | Cortex | p-Akt/total Akt | 8, 6 | 0.0731 ± 0.0339 | 0.0739 ± 0.0338 | 1.01 | 0.97 | 1.00 | 0.02 (-1.04 to 1.08) |
| 12 months | Cortex | Total tau | 8, 6 | 0.366 ± 0.0804 | 0.418 ± 0.162 | 1.14 | 0.50 | 0.75 | 0.40 (-0.67 to 1.47) |

| **Age** | **Region** | **Measure** | **n (WT, Tg2576)** | **WT mean ± SD** | **Tg2576 mean ± SD** | **Fold change** | **Welch p** | **Mann–Whitney p** | **Hedges’ g (95% CI)** |
| --- | --- | --- | --- | --- | --- | --- | --- | --- | --- |
| 12 months | Cortex | p-tau (Ser396) | 8, 6 | 0.949 ± 0.255 | 1.19 ± 0.346 | 1.26 | 0.18 | 0.18 | 0.77 (-0.33 to 1.87) |
| 12 months | Cortex | p-tau (Ser396)/total tau | 8, 6 | 2.63 ± 0.719 | 3.17 ± 1.41 | 1.21 | 0.42 | 0.66 | 0.48 (-0.60 to 1.55) |
| 12 months | Cortex | p-tau (Thr181, AT270) | 8, 6 | 0.0527 ± 0.00927 | 0.0401 ± 0.0126 | 0.76 | 0.07 | 0.08 | -1.10 (-2.23 to 0.03) |
| 12 months | Cortex | p-tau (Thr181)/total tau | 8, 6 | 0.149 ± 0.0378 | 0.101 ± 0.0268 | 0.68 | $< 0.05$ | $< 0.05$ | -1.33 (-2.50 to -0.16) |
| 12 months | Hippocampus | Total GSK-3α | 7, 4 | 0.705 ± 0.0578 | 0.771 ± 0.0741 | 1.09 | 0.18 | 0.16 | 0.95 (-0.34 to 2.24) |
| 12 months | Hippocampus | Total GSK-3β | 7, 4 | 0.127 ± 0.0163 | 0.142 ± 0.0198 | 1.12 | 0.25 | 0.32 | 0.78 (-0.49 to 2.05) |
| 12 months | Hippocampus | p-GSK-3α (Tyr279) | 6, 5 | 0.25 ± 0.159 | 0.141 ± 0.0476 | 0.57 | 0.16 | 0.18 | -0.81 (-2.04 to 0.43) |
| 12 months | Hippocampus | p-GSK-3β (Tyr216) | 7, 5 | 0.175 ± 0.136 | 0.105 ± 0.0323 | 0.60 | 0.23 | 0.53 | -0.60 (-1.77 to 0.57) |
| 12 months | Hippocampus | Tyr279/GSK-3α | 6, 4 | 0.342 ± 0.197 | 0.204 ± 0.0767 | 0.60 | 0.17 | 0.26 | -0.77 (-2.08 to 0.54) |
| 12 months | Hippocampus | Tyr216/GSK-3β | 7, 4 | 1.34 ± 0.93 | 0.807 ± 0.213 | 0.60 | 0.19 | 0.41 | -0.64 (-1.90 to 0.62) |
| 12 months | Hippocampus | Total Akt | 7, 5 | 0.618 ± 0.261 | 0.412 ± 0.157 | 0.67 | 0.12 | 0.15 | -0.85 (-2.04 to 0.35) |

Values are signals normalised to GAPDH (arbitrary units) or per-animal phosphorylated/total ratios. Fold change is the Tg2576 mean divided by the WT mean. p-values are from the two-sided Welch’s t-test and the exact two-sided Mann–Whitney U test. Hedges’ g is positive when Tg2576 values are higher. Ser21/GSK-3α denotes p-GSK-3α (Ser21)/total GSK-3α, and likewise for the other ratios.
