## Supplementary Data 3: analysis scripts for "Activating and inhibitory phosphorylation of glycogen synthase kinase-3 in the Tg2576 mouse model of Alzheimer’s disease"

### analysis_12month_2026-10-19.py

```python
"""12-month Tg2576 data: genotype-label check against the Compass exports, 19 October 2026.

Run from Review_2026-10-18/ (the folder that holds 12month_source_extract/):
    python3 analysis_12month_2026-10-19.py
Needs numpy, scipy. Inputs:
    12month_source_extract/            Compass peak exports and Prism files pulled from
                                       "PhD projects.zip/PhD projects/1_GSK-3 Project/2_Tg2576 studies/2_12-month-old/"
    ../Review_2026-09-21/Reproducibility/inputs/data_audit_tables.json   (Figure 4 Prism tables as used in the manuscript)
"""
import csv, re, html, json, glob, collections, numpy as np
from pathlib import Path
from scipy import stats

ROOT = Path(__file__).resolve().parent
EXT = ROOT / '12month_source_extract'
tables = json.load(open(ROOT.parent / 'Review_2026-09-21/Reproducibility/inputs/data_audit_tables.json'))


def peaks(path):
    """Compass 'Peaks Named.txt' -> {sample: {peak: {area, height}}} (first 'Sample' column = sample name)."""
    rows = list(csv.reader(open(path, encoding='utf8', errors='replace'), delimiter='\t'))
    ix = {}
    for i, h in enumerate(rows[0]):
        ix.setdefault(h, i)
    out = collections.OrderedDict()
    for r in rows[1:]:
        if len(r) < len(rows[0]) - 1:
            continue
        s = r[ix['Sample']].strip('"'); name = r[ix['Name']].strip('"')
        try:
            out.setdefault(s, {})[name] = dict(area=float(r[ix['Area']]), height=float(r[ix['Height']]))
        except ValueError:
            pass
    return out


def prism(region, title):
    src = f'Figures/Figure 4/{region}/Analysis of 12mon Tg2576&WT.pzfx'
    for tb in tables:
        if tb['source'] == src and tb['title'] == title:
            return [np.array(c['values'], float) for c in tb['columns']]


def pzfx(path):
    x = open(path, encoding='utf8', errors='replace').read(); out = {}
    for m in re.finditer(r'<Table [^>]*>\s*<Title>(.*?)</Title>(.*?)</Table>', x, re.S):
        cols = []
        for c in re.finditer(r'<YColumn[^>]*>\s*<Title>(.*?)</Title>(.*?)</YColumn>', m.group(2), re.S):
            cols.append((html.unescape(c.group(1)), np.array([float(v) for v in re.findall(r'<d>([-+0-9.eE]+)</d>', c.group(2))])))
        out[html.unescape(m.group(1))] = cols
    return out


def identify(values, pk, peak, tol=0.003):
    """Name the sample behind each Prism value (area / GAPDH area from the same capillary); closest unused sample within tol."""
    ids, used = [], set()
    for v in values:
        if v == 0:
            ids.append('0'); continue
        cand = sorted((abs(d[peak]['area'] / d['GAPDH']['area'] / v - 1), s) for s, d in pk.items()
                      if peak in d and 'GAPDH' in d and d['GAPDH']['area'] and s not in used)
        hit = next((s for err, s in cand if err < tol), None)
        ids.append(hit or '?')
        if hit: used.add(hit)
    return ids


M = EXT / '12mon Tg & WT & 6mon'
K = EXT / '2_12-month-old/12mon Kindling'

# ---------- 1. capillary order of the March 2021 (cortex) runs, from the Compass run files
print('1. Sample order in the February/March 2021 Wes runs (run.xml / edit xml inside the .cbz files)')
for cbz in sorted(M.glob('*/*_cbz')):
    ed = sorted(cbz.glob('edit_*.xml'))
    src = ed[-1] if ed else None
    if not src:
        continue
    names = re.findall(r'<WellContent Name="([^"]*)"', open(src, encoding='utf8', errors='replace').read())
    names = [n for n in names if n not in ('Biot. Ladder', 'Antibody Diluent', 'Blocking') and not re.search(r'[A-Za-z]{3,}', n)]
    print(f'   {cbz.parent.name:45s} {names}')

# ---------- 2. which animals sit in the Prism WT and Tg columns (exact value matching)
print('\n2. Animals behind the Prism 12-month columns (matched as peak area / GAPDH area, 0.2% tolerance)')
tau = peaks(next(M.glob('090321_Tau-5/*/Peaks Named.txt')))
s396 = peaks(next(M.glob('150321_Akt/*p-Tau S396*/Peaks Named.txt')))
for title, pk, peak in [('Tau-5', tau, 'Tau-5'), ('p-Tau S396 alone', s396, 'p-Tau S396')]:
    p = prism('cortex', title)
    print(f'   cortex {title:18s} WT column = {identify(p[0], pk, peak)}   Tg column = {identify(p[1], pk, peak)}')
six = pzfx(next(M.glob('12mon Analysis/12mon&6mon/*.pzfx')))
for title, pk, peak in [('Tau-5', tau, 'Tau-5'), ('p-Tau S396 alone', s396, 'p-Tau S396')]:
    for cname, vals in six[title]:
        print(f'   6-vs-12 file {title:18s} column {cname!r:12s} = {identify(vals, pk, peak)}')
tot = peaks(next(K.glob('Total GSK-3/hippocampus/*/Peaks Named.txt')))
```

```
for title, peak in [('Total GSK-3alpha', 'GSK-3alpha'), ('Total GSK-3beta', 'GSK-3beta')]:
    p = prism('hippocampus', title)
    print(f'   hippocampus {title:14s} WT column = {identify(p[0], tot, peak)}   Tg column = {identify(p[1], tot, peak)}')
hip = peaks(next(K.glob('p-GSK-3/hippocampus/*Y216279*/Peaks Named.txt')))
gap = peaks(K / 'p-GSK-3/hippocampus/GAPDH/Peaks Named.txt')
for s in hip:
    if s in gap and 'GAPDH' in gap[s]:
        hip[s]['GAPDH'] = gap[s]['GAPDH']   # the Tyr run was normalised to a separate GAPDH run
for title, peak in [('p-GSK-3beta Y216 alone', 'p-GSK-3beta'), ('p-GSK-3alpha Y279 alone', 'p-GSK-3alpha')]:
    p = prism('hippocampus', title)
    print(f'   hippocampus {title:22s} WT column = {identify(p[0], hip, peak)}   Tg column = {identify(p[1], hip, peak)}')
print("   ('?' = value not reproducible from the export; see note on animal 32)")

# ---------- 3. genotype sheet from the kindling study
print('\n3. Kindling sample sheet (Kindling samples for WB analysis.xlsx): Tg kindled 40,17,33,19,20,73,79,239,243,242; WT kindled 
18,35,21,32,92,231,237,235;')
print('   Tg sham 34,95,90,76,92; WT sham 16,91,78,74,96,77.  Hippocampus Prism labels agree with this sheet; cortex Prism labels a
re its mirror image.')

# ---------- 4. corrected 12-month statistics
def hedges(a, b):
    na, nb = len(a), len(b); sp = np.sqrt(((na - 1) * a.var(ddof=1) + (nb - 1) * b.var(ddof=1)) / (na + nb - 2)); J = 1 - 3 / (4 * 
(na + nb) - 9)
    d = (b.mean() - a.mean()) / sp; se = np.sqrt((na + nb) / (na * nb) + d * d / (2 * (na + nb))) * J
    return d * J, d * J - 1.96 * se, d * J + 1.96 * se


def both(a, b):
    return stats.ttest_ind(a, b).pvalue, stats.mannwhitneyu(a, b, alternative='two-sided', method='exact').pvalue


print('\n4. 12-month cortex with the column labels swapped back (Tg = 19,20,34,76,77,90,96; WT = 16,32,74,78,91,92,95); Tyr279 non-
detects (91, 95) treated as missing')
print(f"   {'endpoint':26s} {'Tg/WT as saved':>14s} {'Tg/WT corrected':>16s} {'p(t)':>7s} {'p(MW)':>7s}  g (95% CI)")
for title in ['Total GSK-3alpha', 'Total GSK-3beta', 'p-GSK-3alpha S21 alone', 'p-GSK-3alpha S21/Total', 'p-GSK-3alpha Y279 alone',
 'p-GSK-3alpha Y279/Total',
              'p-GSK-3beta Y216 alone', 'p-GSK-3beta Y216/Total', 'Total Akt', 'p-Akt alone', 'p-Akt/Total', 'Tau-5', 'p-Tau S396 a
lone', 'p-TAu S396/Total', 'p-Tau AT270 alone', 'p-Tau AT270/Total']:
    c = prism('cortex', title); wt, tg = c[1], c[0]
    if 'Y279' in title:
        wt = wt[wt > 0]
    pt, pm = both(wt, tg); g, lo, hi = hedges(wt, tg)
    print(f'   {title:26s} {c[1].mean() / c[0].mean():14.2f} {tg.mean() / wt.mean():16.2f} {pt:7.3f} {pm:7.3f}  {g:+.2f} ({lo:+.2f}
, {hi:+.2f})')

print('\n5. 12-month hippocampus: data-entry corrections')
WT = ['16', '32', '74', '78', '91', '92']; TG = ['19', '20', '34', '76', '77', '90']
pb = lambda s: hip[s]['p-GSK-3beta']['area'] / gap[s]['GAPDH']['area']
pa = lambda s: hip[s]['p-GSK-3alpha']['area'] / gap[s]['GAPDH']['area']
wt = np.array([pb(s) for s in WT]); tg = np.array([pb(s) for s in TG]); pt, pm = both(wt, tg); g, lo, hi = hedges(wt, tg)
print(f'   Tyr216 signal, animal 32 restored to measured 0.462 (Prism holds 0.231 for both alpha and beta): Tg/WT={tg.mean() / wt.m
ean():.2f} p(t)={pt:.3f} p(MW)={pm:.3f} g={g:+.2f} ({lo:+.2f}, {hi:+.2f})')
wt = np.array([pa(s) for s in WT if s != '32']); tg = np.array([pa(s) for s in TG]); pt, pm = both(wt, tg); g, lo, hi = hedges(wt, 
tg)
print(f'   Tyr279 signal, animal 32 non-detect removed (n=5/6):                                        Tg/WT={tg.mean() / wt.mean()
:.2f} p(t)={pt:.3f} p(MW)={pm:.3f} g={g:+.2f} ({lo:+.2f}, {hi:+.2f})')
for title in ['Total GSK-3alpha', 'Total GSK-3beta']:
    p = prism('hippocampus', title); tg = p[1][p[1] > 0.05]
    pt, pm = both(p[0], tg); g, lo, hi = hedges(p[0], tg)
    print(f'   {title}, animal 34 failed capillary removed (n=6/5):  Tg/WT={tg.mean() / p[0].mean():.2f} p(t)={pt:.3f} p(MW)={pm:.3
f} g={g:+.2f} ({lo:+.2f}, {hi:+.2f})')

# ======================================================================================
# 6. Gel-verified genotypes (Tg2576 Genotyping/Tg2576_genotype_record.xlsx; gels 250718, 270718, 220818; T series)
#    and the 12-month results rebuilt from the Compass exports (peak area / GAPDH area of the same capillary)
# ======================================================================================
GENO = {'16': 'WT', '19': 'Tg', '20': 'Tg', '32': 'WT', '34': 'Tg', '74': 'WT', '76': 'Tg', '77': 'WT', '78': 'WT', '90': 'Tg', '91
': 'WT', '92': 'WT', '95': 'Tg', '96': 'WT'}
print('\n6. Gel-verified 12-month genotypes:', GENO)
print('   Cortex Prism file: "WT" column = 5 Tg + 77, 96 (WT); "Tg" column = 6 WT + 95 (Tg).  Hippocampus Prism file: "Tg" column i
ncludes 77 (WT).')
print('   6-month cohort is the J series (Juliana\'s samples): gel 220818 confirms the workbook labels for J86, J87, J89, J90, J91,
 J93, J95, J96, J97, J98, J100 (11/11); 77, 80, 83 not on an archived gel.')

CX12 = ['19', '20', '34', '76', '77', '90-2', '96-2', '16', '32', '74', '78', '91', '92', '95']
HIP12 = ['16', '32', '74', '78', '91', '92', '19', '20', '34', '76', '77', '90']
rebuilt = collections.defaultdict(dict)   # (region, endpoint) -> {animal: value}


def take(region, path, peakmap, animals, gapdh_from=None):
    pk = peaks(path); gp = peaks(gapdh_from) if gapdh_from else None
    for s in animals:
        d = pk.get(s)
        if not d:
            continue
        gap = gp[s]['GAPDH']['area'] if gp and s in gp else d.get('GAPDH', {}).get('area')
        if not gap:
            continue
        a_id = s.replace('-2', '')
        for peak, label in peakmap.items():
            if peak in d and d[peak]['area'] > 0:          # zero area = non-detect, left out
                rebuilt[(region, label)][a_id] = d[peak]['area'] / gap
        if 'Akt-1' in d and 'Akt-2' in d:
            rebuilt[(region, 'total Akt (Akt-1 + Akt-2)')][a_id] = (d['Akt-1']['area'] + d['Akt-2']['area']) / gap
```

```
take('cortex', next(M.glob('120321*/*/Peaks Named.txt')), {'GSK-3alpha': 'p-Tyr279', 'GSK-3beta': 'p-Tyr216'}, CX12)
take('cortex', next(M.glob('p-GSK-3 S921/second run/*/Peaks Named.txt')), {'p-GSK-3alpha': 'p-Ser21', 'p-GSK-3beta': 'p-Ser9'}, CX1
2)
take('cortex', next(M.glob('090321*/*/Peaks Named.txt')), {'Tau-5': 'total tau'}, CX12)
take('cortex', next(M.glob('150321*/*S396*/Peaks Named.txt')), {'p-Tau S396': 'p-tau S396'}, CX12)
take('hippocampus', next(K.glob('Total GSK-3/hippocampus/*/Peaks Named.txt')), {'GSK-3alpha': 'total GSK-3a', 'GSK-3beta': 'total G
SK-3b'}, HIP12)
take('hippocampus', next(K.glob('p-GSK-3/hippocampus/*Y216279*/Peaks Named.txt')), {'p-GSK-3alpha': 'p-Tyr279', 'p-GSK-3beta': 'p-T
yr216'}, HIP12, gapdh_from=K / 'p-GSK-3/hippocampus/GAPDH/Peaks Named.txt')
take('hippocampus', next(K.glob('Akt/hippocampus/*/Peaks Named.txt')), {}, HIP12)
for k in ('total GSK-3a', 'total GSK-3b'):
    rebuilt[('hippocampus', k)].pop('34', None)         # failed capillary
for region in ('cortex', 'hippocampus'):
    for num, den, lab in [('p-Tyr279', 'total GSK-3a', 'Tyr279/total'), ('p-Tyr216', 'total GSK-3b', 'Tyr216/total'), ('p-tau S396'
, 'total tau', 'p-tau S396/total tau')]:
        for a in rebuilt.get((region, num), {}):
            if a in rebuilt.get((region, den), {}):
                rebuilt[(region, lab)][a] = rebuilt[(region, num)][a] / rebuilt[(region, den)][a]

print('\n7. 12-month results from the Compass exports with verified genotypes (Tg relative to WT)')
print(f"   {'region':12s}{'endpoint':22s}{'n WT/Tg':>8s}{'Tg/WT':>7s}{'p(t)':>8s}{'p(MW)':>8s}  g (95% CI)")
for (region, ep), d in sorted(rebuilt.items(), key=lambda kv: (kv[0][0] != 'cortex', kv[0][1])):
    wt = np.array([v for a, v in d.items() if GENO[a] == 'WT']); tg = np.array([v for a, v in d.items() if GENO[a] == 'Tg'])
    pt, pm = both(wt, tg); g, lo, hi = hedges(wt, tg)
    print(f'   {region:12s}{ep:22s}{len(wt):>4d}/{len(tg):<3d}{tg.mean() / wt.mean():7.2f}{pt:8.3f}{pm:8.3f}  {g:+.2f} ({lo:+.2f}, 
{hi:+.2f})')
print('   (cortex total GSK-3, Akt and AT270 runs have no saved export: re-export from the .cbz files in 040321, 080321 and 150321 
to complete this table)')
```

### analysis_2026-10-19.py

```
"""Per-animal re-analysis of the 6-month Tg2576 GSK-3 data, 19 October 2026.

Run from the manuscript folder (the one containing Review_2026-09-21/):
    python3 analysis_2026-10-19.py
Needs numpy, scipy, openpyxl. Inputs are the September review package files:
    Review_2026-09-21/Reproducibility/inputs/data_audit_tables.json   (extracted Prism tables)
    Review_2026-09-21/Audit_evidence/data_audit_excel_cells.json       (WES Compass export of 31 Jan 2019, with sample IDs)
    Review_2026-09-21/Corrected_data/Tg2576-WB-GSK-090119-Analysis-1_I33_corrected.xlsx (western-blot workbook with animal IDs)
"""
import json, re, collections, numpy as np, openpyxl
from scipy import stats
from pathlib import Path

ROOT = Path(__file__).resolve().parent
PKG = ROOT / 'Review_2026-09-21' if (ROOT / 'Review_2026-09-21').exists() else ROOT.parent / 'Review_2026-09-21'
tables = json.load(open(PKG / 'Reproducibility/inputs/data_audit_tables.json'))
cells = json.load(open(PKG / 'Audit_evidence/data_audit_excel_cells.json'))
wb = openpyxl.load_workbook(PKG / 'Corrected_data/Tg2576-WB-GSK-090119-Analysis-1_I33_corrected.xlsx', data_only=True)['Sheet1']

WT = [77, 86, 87, 91, 95, 97, 98]
TG = [80, 83, 89, 90, 93, 96, 100]


def prism(title, src='6-month Tg2576.pzfx'):
    for tb in tables:
        if tb['source'] == src and tb['title'] == title:
            return [np.array(c['values'], float) for c in tb['columns']]
    raise KeyError(title)


# ---------- western-blot workbook: totals and serine phosphorylation, animal IDs explicit
D = {}
for r in range(3, 17):
    i = wb.cell(r, 1).value
    D[i] = dict(hip_totA=wb.cell(r, 5).value, hip_totB=wb.cell(r, 8).value, cx_totA=wb.cell(r, 13).value, cx_totB=wb.cell(r, 16).va
lue)
for r in range(20, 34):
    i = wb.cell(r, 1).value
    D[i].update(hip_S21=wb.cell(r, 8).value, hip_S21r=wb.cell(r, 9).value, hip_S9=wb.cell(r, 12).value, hip_S9r=wb.cell(r, 14).valu
e,
                cx_S21=wb.cell(r, 21).value, cx_S21r=wb.cell(r, 22).value, cx_S9=wb.cell(r, 24).value, cx_S9r=wb.cell(r, 25).value)
assert set(D) == set(WT + TG)

# ---------- 1. which totals divide the saved Tyr/total ratios?
print('1. Denominators of the saved 6-month Tyr/total ratio tables')
for reg, sr, key in [('Rcx', 'RCx', 'cx'), ('Rhip', 'RHip', 'hip')]:
    for iso, alone_t, ratio_t, totk in [('a', f'{sr} pGSK-3alpha Y279 alone', f'310119-WES-{reg}-pGSK-3a 279', 'totA'),
                                        ('b', f'{sr} p{"-" if sr == "RHip" else ""}GSK-3beta Y216 alone', f'310119-WES-{reg}-pGSK-3
b 216', 'totB')]:
        alone, ratio = prism(alone_t), prism(ratio_t)
        for g, lab in enumerate(['col labelled WT', 'col labelled Tg']):
            implied = alone[g] / ratio[g]
            ids = []
            for v in implied:
                hit = [i for i in D if abs(D[i][f'{key}_{totk}'] - v) / v < 1e-3]
                ids.append(hit[0] if hit else None)
            geno = ['Tg' if i in TG else 'WT' if i in WT else '?' for i in ids]
            print(f'   {reg} GSK-3{iso} {lab}: divided by totals of mice {ids} -> {set(geno)}')

# ---------- 2. independent check against the 31 Jan 2019 WES export (sample IDs in column A)
print('\n2. Agreement with the 31-Jan-2019 WES run (6 overlapping animals per group), Spearman rho')
c = [x for x in cells if 'Peaks analysis' in x['file']][0]
rows = collections.defaultdict(dict)
for it in c['cells']:
    m = re.match(r'([A-Z]+)(\d+)', it['cell']); rows[int(m.group(2))][m.group(1)] = it['value']
S = {}
for r in sorted(rows):
    d = rows[r]
    if not isinstance(d.get('A'), int):
        continue
    s = S.setdefault((d['A'], d['B']), {})
    if d['I'] == 'GAPDH': s['gapdh'] = d['N']
    elif 'Y216' in d['I']: s['b'] = d['N']
    elif 'Y279' in d['I']: s['a'] = d['N']
for reg in ['RCx', 'RHip']:
    for iso, alone_t in [('a', f'{reg} pGSK-3alpha Y279 alone'), ('b', f'{reg} p{"-" if reg == "RHip" else ""}GSK-3beta Y216 alone'
)]:
        jan = {i: S[(i, reg)][iso] / S[(i, reg)]['gapdh'] for i in [k[0] for k in S if k[1] == reg]}
        alone = prism(alone_t)
        fin = np.concatenate([alone[0][1:], alone[1][1:]])          # drop first row of each column (mice 77 / 80 absent from the J
an run)
        as_labelled = np.concatenate([[jan[i] for i in WT[1:]], [jan[i] for i in TG[1:]]])
        swapped = np.concatenate([[jan[i] for i in TG[1:]], [jan[i] for i in WT[1:]]])
        print(f'   {reg} {iso}: as labelled rho={stats.spearmanr(fin, as_labelled)[0]:+.2f}   swapped (col1 = Tg) rho={stats.spearm
anr(fin, swapped)[0]:+.2f}')

# ---------- per-animal table with corrected labels: col 1 = Tg (IDs ascending), col 2 = WT
for reg, sr in [('cx', 'RCx'), ('hip', 'RHip')]:
    a = prism(f'{sr} pGSK-3alpha Y279 alone'); b = prism(f'{sr} p{"-" if sr == "RHip" else ""}GSK-3beta Y216 alone')
    ra = prism(f'310119-WES-{"Rcx" if reg == "cx" else "Rhip"}-pGSK-3a 279'); rb = prism(f'310119-WES-{"Rcx" if reg == "cx" else "R
hip"}-pGSK-3b 216')
    for k, i in enumerate(TG): D[i].update({f'{reg}_Y279': a[0][k], f'{reg}_Y216': b[0][k], f'{reg}_Y279r': ra[0][k], f'{reg}_Y216r
': rb[0][k]})
```

```
    for k, i in enumerate(WT): D[i].update({f'{reg}_Y279': a[1][k], f'{reg}_Y216': b[1][k], f'{reg}_Y279r': ra[1][k], f'{reg}_Y216r
': rb[1][k]})
exact = 0
for i in WT + TG:
    for reg in ['cx', 'hip']:
        for s_, t_, r_ in [('Y279', 'totA', 'Y279r'), ('Y216', 'totB', 'Y216r')]:
            rel = abs(D[i][f'{reg}_{s_}'] / D[i][f'{reg}_{t_}'] / D[i][f'{reg}_{r_}'] - 1)
            assert rel < 0.05, (i, reg, s_)
            exact += rel < 1e-3
print(f'   (under the swapped labelling every saved ratio equals that animal\'s own Tyr signal / own total: {exact}/56 exact, rest 
within 3%)')

wt = lambda k: np.array([D[i][k] for i in WT]); tg = lambda k: np.array([D[i][k] for i in TG])


def hedges(a, b):
    na, nb = len(a), len(b); sp = np.sqrt(((na - 1) * a.var(ddof=1) + (nb - 1) * b.var(ddof=1)) / (na + nb - 2)); J = 1 - 3 / (4 * 
(na + nb) - 9)
    d = (b.mean() - a.mean()) / sp; se = np.sqrt((na + nb) / (na * nb) + d * d / (2 * (na + nb))) * J
    return d * J, d * J - 1.96 * se, d * J + 1.96 * se


# ---------- 3. corrected group comparisons
print('\n3. 6-month genotype comparisons with corrected labels (Tg vs WT)')
for k in ['cx_S21r', 'cx_S9r', 'hip_S21r', 'hip_S9r', 'cx_Y279', 'cx_Y216', 'hip_Y279', 'hip_Y216', 'cx_Y279r', 'cx_Y216r', 'hip_Y2
79r', 'hip_Y216r']:
    a, b = wt(k), tg(k); g, lo, hi = hedges(a, b)
    print(f'   {k:10s} Tg/WT={b.mean() / a.mean():5.2f}  p(t)={stats.ttest_ind(a, b).pvalue:.4f}  p(MW)={stats.mannwhitneyu(a, b, a
lternative="two-sided", method="exact").pvalue:.4f}  g={g:+.2f} ({lo:+.2f}, {hi:+.2f})')

# ---------- 4. paired interaction tests
print('\n4. Genotype x region (paired within animal, log scale)')
for name, cx, hip in [('Ser21/total', 'cx_S21r', 'hip_S21r'), ('Ser9/total', 'cx_S9r', 'hip_S9r'), ('Tyr279 signal', 'cx_Y279', 'hi
p_Y279'),
                      ('Tyr216 signal', 'cx_Y216', 'hip_Y216'), ('Tyr279/total', 'cx_Y279r', 'hip_Y279r'), ('Tyr216/total', 'cx_Y21
6r', 'hip_Y216r')]:
    dWT = np.log(wt(hip)) - np.log(wt(cx)); dTG = np.log(tg(hip)) - np.log(tg(cx))
    print(f'   {name:14s} p(t)={stats.ttest_ind(dWT, dTG).pvalue:.4f}  p(MW)={stats.mannwhitneyu(dWT, dTG, alternative="two-sided",
 method="exact").pvalue:.4f}')
print('   Genotype x site (Ser vs Tyr of the same isoform, same region)')
for reg in ['cx', 'hip']:
    for iso, s, y in [('alpha', f'{reg}_S21r', f'{reg}_Y279r'), ('beta', f'{reg}_S9r', f'{reg}_Y216r')]:
        dWT = np.log(wt(s)) - np.log(wt(y)); dTG = np.log(tg(s)) - np.log(tg(y))
        print(f'   {reg} {iso}: p(t)={stats.ttest_ind(dWT, dTG).pvalue:.4f}')
print('   Genotype x isoform (Ser21/total vs Ser9/total)')
for reg in ['cx', 'hip']:
    dWT = np.log(wt(f'{reg}_S21r')) - np.log(wt(f'{reg}_S9r')); dTG = np.log(tg(f'{reg}_S21r')) - np.log(tg(f'{reg}_S9r'))
    print(f'   {reg}: p(t)={stats.ttest_ind(dWT, dTG).pvalue:.4f}')

# ---------- 5. per-animal correlations
print('\n5. Per-animal Spearman correlations (14 animals; genotype-adjusted in brackets)')
gvec = np.array([0] * 7 + [1] * 7)
def adj(v):
    v = stats.rankdata(v); return v - np.array([v[gvec == k].mean() for k in gvec])
for k1, k2 in [('cx_S21r', 'cx_Y279r'), ('cx_S9r', 'cx_Y216r'), ('hip_S21r', 'hip_Y279r'), ('hip_S9r', 'hip_Y216r'), ('cx_S21r', 'c
x_S9r'), ('hip_S21r', 'hip_S9r')]:
    x = np.concatenate([wt(k1), tg(k1)]); y = np.concatenate([wt(k2), tg(k2)])
    r, p = stats.spearmanr(x, y); ra = stats.pearsonr(adj(x), adj(y))[0]
    print(f'   {k1} vs {k2}: rho={r:+.2f} (p={p:.3f}) [{ra:+.2f}]')

# ---------- 6. ANCOVA for hippocampal p-tau Ser396 (Figure 3 file; row pairing verified via the saved ratio table)
print('\n6. ANCOVA log(p-tau Ser396) ~ genotype + log(total tau), hippocampus 6 months')
src = 'Figures/Figure 3/6mon Tg2576 hippocampus Analysis of Akt and Tau.pzfx'
tau = prism('Tau-5', src); p396 = prism('p-Tau S396 alone', src); rat = prism('p-Tau S396/Tau-5', src)
tauWT = np.delete(tau[0], 1); assert np.allclose(p396[0] / tauWT, rat[0], rtol=1e-3)
y = np.log(np.concatenate([p396[0], p396[1]])); x = np.log(np.concatenate([tauWT, tau[1]])); g = np.array([0] * 6 + [1] * 7)
X = np.column_stack([np.ones(13), g, x]); beta = np.linalg.lstsq(X, y, rcond=None)[0]
res = y - X @ beta; cov = (res @ res / 10) * np.linalg.inv(X.T @ X); se = np.sqrt(np.diag(cov)); pv = 2 * stats.t.sf(np.abs(beta / 
se), 10)
print(f'   genotype {beta[1]:+.3f} log units (Tg/WT {np.exp(beta[1]):.2f}), p={pv[1]:.3f}; total-tau slope {beta[2]:+.2f} (p={pv[2]
:.2f})')
print('   NOTE: the genotype labels of the Figure 3 and 12-month WES tables are unverified; confirm against Compass sample names.')
```

### build_master_dataset_2026-10-19.py

```
"""Build the master per-animal dataset for the Tg2576 GSK-3 paper (6- and 12-month cohorts).

Inputs
  data/per_animal_6m.json                       6-month GSK-3 endpoints (WB 090119 + final Wes Tyr run), keyed by animal
  outputs/per_animal_12month_from_Compass.csv   12-month endpoints rebuilt from the Compass exports (analysis_12month_2026-10-19.py
)
  m6/6month_source_extract/...                  6-month Akt / tau Compass exports (May and Sept 2021 runs)

Rules
  * Every Wes value is peak area / GAPDH peak area of the SAME capillary.
  * A capillary whose GAPDH area is below 5 % of the run median is a failed capillary: all its peaks are missing.
  * A target peak Compass did not find (area 0) in an otherwise good capillary is a non-detect: missing for that endpoint.
  * Ratios (phospho / total) are per-animal ratios of the two normalised values.
  * Genotypes are the gel-verified ones (19 Oct 2026).
"""
import sys, os, json, csv, collections, statistics
sys.path.insert(0, os.path.join(os.path.dirname(os.path.abspath(__file__))))
from compass2 import parse_peaks, parse_groups_area

ROOT = '/home/claude/gsk3'
M6 = os.path.join(ROOT, 'm6', '6month_source_extract')
OUT = '/mnt/user-data/outputs'

GENO6 = {**{a: 'WT' for a in ['77', '86', '87', '91', '95', '97', '98']},
         **{a: 'Tg' for a in ['80', '83', '89', '90', '93', '96', '100']}}
GENO12 = {**{a: 'Tg' for a in ['19', '20', '34', '76', '90', '95']},
          **{a: 'WT' for a in ['16', '32', '74', '77', '78', '91', '92', '96']}}
ORDER6 = ['77', '86', '87', '91', '95', '97', '98', '80', '83', '89', '90', '93', '96', '100']
ORDER12 = ['16', '32', '74', '77', '78', '91', '92', '96', '19', '20', '34', '76', '90', '95']

rows = []          # long format
qc = []            # exclusions log


def add(cohort, animal, geno, region, endpoint, value, source, norm, note=''):
    rows.append(dict(cohort=cohort, animal=animal, genotype=geno, region=region, endpoint=endpoint,
                     value=('' if value is None else f'{value:.6g}'), source_run=source, normalisation=norm, note=note))


# ---------------------------------------------------------------- 6-month GSK-3 (already verified 19 Oct)
d6 = json.load(open(os.path.join(ROOT, 'data', 'per_animal_6m.json')))
GSK6 = [  # key suffix, endpoint, source, normalisation
    ('totA', 'total GSK-3a', 'WB 090119 (Tg2576-WB-GSK-090119-Analysis-1.xlsx)', 'band volume / GAPDH'),
    ('totB', 'total GSK-3b', 'WB 090119', 'band volume / GAPDH'),
    ('S21', 'p-Ser21 GSK-3a', 'WB 090119', 'band volume / GAPDH'),
    ('S9', 'p-Ser9 GSK-3b', 'WB 090119', 'band volume / GAPDH'),
    ('S21r', 'Ser21/total GSK-3a', 'WB 090119', 'phospho / total (same blot set)'),
    ('S9r', 'Ser9/total GSK-3b', 'WB 090119', 'phospho / total (same blot set)'),
    ('Y279', 'p-Tyr279 GSK-3a', 'Wes final Tyr run (Prism tables; column labels corrected 19 Oct)', 'as in Prism (GAPDH-normalised)
'),
    ('Y216', 'p-Tyr216 GSK-3b', 'Wes final Tyr run (Prism tables; column labels corrected 19 Oct)', 'as in Prism (GAPDH-normalised)
'),
    ('Y279r', 'Tyr279/total GSK-3a', 'Wes Tyr / WB total', 'phospho (Wes) / total (WB)'),
    ('Y216r', 'Tyr216/total GSK-3b', 'Wes Tyr / WB total', 'phospho (Wes) / total (WB)'),
]
for a in ORDER6:
    for region, pre in (('cortex', 'cx_'), ('hippocampus', 'hip_')):
        for k, ep, src, norm in GSK6:
            v = d6[a].get(pre + k)
            add('6-month', a, GENO6[a], region, ep, v, src, norm)

# ---------------------------------------------------------------- 6-month Akt / tau from the Compass exports
FAIL_FRACTION = 0.05


def wes_values(table, target, label, gapdh='GAPDH', primary=None, sum_targets=None):
    """table: output of parse_peaks / parse_groups_area. Returns {animal: value or None}, logging QC."""
    sel = {k: v for k, v in table.items() if (primary is None or v['primary'] == primary) and k[0] in GENO6}
    gvals = [v['peaks'][gapdh]['area'] for v in sel.values() if gapdh in v['peaks'] and v['peaks'][gapdh]['area'] > 0]
    med = statistics.median(gvals)
    out = {}
    for (s, cap), v in sel.items():
        g = v['peaks'].get(gapdh, {}).get('area', 0.0)
        if g < FAIL_FRACTION * med:
            qc.append((label, s, cap, f'failed capillary (GAPDH area {g:.0f}, run median {med:.0f}) -> all peaks missing'))
            out[s] = None
            continue
        if sum_targets:
            parts = [v['peaks'].get(t, {}).get('area', 0.0) for t in sum_targets]
            missing = [t for t, p in zip(sum_targets, parts) if p < 1]
            if len(missing) == len(sum_targets):
                qc.append((label, s, cap, 'no target peak found -> missing')); out[s] = None; continue
            if missing:
                qc.append((label, s, cap, f'{"+".join(missing)} peak not found; value = {"+".join(t for t in sum_targets if t not i
n missing)} only'))
            out[s] = sum(parts) / g
        else:
            t = v['peaks'].get(target, {}).get('area', 0.0)
            if t < 1:
                qc.append((label, s, cap, f'{target} peak not found (area {t}) -> non-detect, missing')); out[s] = None; continue
            out[s] = t / g
    return out
```

```
P = lambda *p: os.path.join(M6, *p)
# cortex
cx_akt = wes_values(parse_peaks(P('Total Akt 130521', 'Peaks Named.txt')), 'Akt', 'cortex total Akt 130521')
pa = parse_peaks(P('Tg2576 p-Akt&p-Tau 110521', '2021-05-11_16-30-38_6monthTg2576_p-Akt_p-Tau_2_Export_1s', 'Peaks Named.txt'))
cx_pakt = wes_values(pa, 'p-Akt', 'cortex p-Akt 110521')
cx_at270 = wes_values(pa, 'p-Tau AT270', 'cortex AT270 110521')
cx_tau = wes_values(parse_peaks(P('Tg2576 Tau-5 120521', '2021-05-12_16-18-44_6Mon_Tg2576_Tau5_Export_Various', 'Peaks Named.txt'))
, 'Tau-5', 'cortex Tau-5 120521')
cx_s396 = wes_values(parse_peaks(P('Tg2576 p-Tau S396 120521', '2021-05-12_19-05-57_6month Tg2576_p-Tau S396_Export_HDR4', 'Peaks N
amed.txt')), 'p-Tau S396', 'cortex S396 120521 HDR4')
# hippocampus
h310 = parse_peaks(P('Akt&Tau Results', 'hippocampus', 'Tau5', '2021-08-31_19-28-07_6monTg2576_Hip_Akt_Tau5_Export_32s', 'Peaks.txt
'))
hip_akt = wes_values(h310, None, 'hippocampus total Akt 310821', primary='Akt/GAPDH', sum_targets=['Akt-1', 'Akt-2'])
hip_tau_a = wes_values(h310, 'Tau-5', 'hippocampus Tau-5 310821', primary='Tau-5/GAPDH')
h06_1s = parse_groups_area(P('Akt&Tau Results', 'hippocampus', 'Tau5', '2021-09-06_17-11-37_6monTg2576_Hip_Tau5_AT270_p-Akt_Export_
1s', 'Capillary Groups Area.txt'))
hip_tau_b = wes_values(h06_1s, 'Tau-5', 'hippocampus Tau-5 060921 (1 s export)', primary='Tau-5/GAPDH')
h06_32s = parse_groups_area(P('Akt&Tau Results', 'hippocampus', 'p-Tau AT270+p-Akt', '2021-09-06_17-11-37_6monTg2576_Hip_Tau5_AT270
_p-Akt_Export_32s', 'Capillary Groups Area.txt'))
hip_pakt = wes_values(h06_32s, 'p-Akt', 'hippocampus p-Akt 060921 (32 s export)', primary='p-Akt/p-Tau AT270/GAPDH')
hip_at270 = wes_values(h06_32s, 'p-Tau AT270', 'hippocampus AT270 060921 (32 s export)', primary='p-Akt/p-Tau AT270/GAPDH')
hip_s396 = wes_values(parse_peaks(P('Akt&Tau Results', 'hippocampus', 'p-Tau S396', '2021-09-06_20-06-51_6monTg2576_Hip_pTau S396_E
xport_8s', 'Peaks Named.txt')), 'p-Tau S396', 'hippocampus S396 060921 (8 s export)')

hip_tau = {}
hip_tau_src = {}
for a in ORDER6:
    if a in hip_tau_a:
        hip_tau[a] = hip_tau_a[a]; hip_tau_src[a] = 'Wes 310821 Hip Akt/Tau-5 (Tau-5 capillaries 16-23)'
    elif a in hip_tau_b:
        hip_tau[a] = hip_tau_b[a]; hip_tau_src[a] = 'Wes 060921 Hip Tau-5/AT270/p-Akt, 1 s export (Tau-5 capillaries 2-7)'
    else:
        hip_tau[a] = None; hip_tau_src[a] = 'not assayed'


def ratio(num, den):
    return {a: (num.get(a) / den.get(a) if num.get(a) and den.get(a) else None) for a in ORDER6}


NORM = 'peak area / same-capillary GAPDH area'
for a in ORDER6:
    g = GENO6[a]
    add('6-month', a, g, 'cortex', 'total Akt', cx_akt.get(a), 'Wes 130521 total Akt', NORM, '' if cx_akt.get(a) is not None else '
failed capillary (GAPDH not detected); Prism carried an unexplained value 0.1037')
    add('6-month', a, g, 'cortex', 'p-Akt Thr308', cx_pakt.get(a), 'Wes 110521 p-Akt/AT270 (1 s export)', NORM)
    add('6-month', a, g, 'cortex', 'p-Akt/total Akt', ratio(cx_pakt, cx_akt)[a], 'ratio of the two runs', 'per-animal ratio')
    add('6-month', a, g, 'cortex', 'total tau', cx_tau.get(a), 'Wes 120521 Tau-5', NORM)
    add('6-month', a, g, 'cortex', 'p-tau S396', cx_s396.get(a), 'Wes 120521 p-Tau S396 (HDR export)', NORM,
        'Prism table used another exposure of the same run (values within 10 %, same ranking); re-export from the .cbz to reproduce
 exactly')
    add('6-month', a, g, 'cortex', 'p-tau S396/total tau', ratio(cx_s396, cx_tau)[a], 'ratio of the two runs', 'per-animal ratio')
    add('6-month', a, g, 'cortex', 'p-tau AT270', cx_at270.get(a), 'Wes 110521 p-Akt/AT270 (1 s export)', NORM)
    add('6-month', a, g, 'cortex', 'p-tau AT270/total tau', ratio(cx_at270, cx_tau)[a], 'ratio of the two runs', 'per-animal ratio'
)

    add('6-month', a, g, 'hippocampus', 'total Akt', hip_akt.get(a), 'Wes 310821 Hip Akt/Tau-5 (Akt capillaries 2-15)', '(Akt-1 + A
kt-2) area / same-capillary GAPDH area',
        'Akt-2 peak not found; value = Akt-1 only' if a in ('90', '93', '96') else '')
    add('6-month', a, g, 'hippocampus', 'p-Akt Thr308', hip_pakt.get(a), 'Wes 060921 Hip Tau-5/AT270/p-Akt (32 s export)', NORM,
        {'83': 'failed capillary (GAPDH not detected)', '97': 'p-Akt peak not found (non-detect)'}.get(a, ''))
    add('6-month', a, g, 'hippocampus', 'p-Akt/total Akt', ratio(hip_pakt, hip_akt)[a], 'ratio of the two runs', 'per-animal ratio'
)
    add('6-month', a, g, 'hippocampus', 'total tau', hip_tau.get(a), hip_tau_src[a], NORM, 'two runs combined (see source_run)')
    add('6-month', a, g, 'hippocampus', 'p-tau S396', hip_s396.get(a), 'Wes 060921 Hip p-Tau S396 (8 s export)', NORM,
        'failed capillary (GAPDH 2 % of run median, S/N 3); Prism also excluded it' if a == '86' else '')
    add('6-month', a, g, 'hippocampus', 'p-tau S396/total tau', ratio(hip_s396, hip_tau)[a], 'ratio of the two runs', 'per-animal r
atio')
    add('6-month', a, g, 'hippocampus', 'p-tau AT270', hip_at270.get(a), 'Wes 060921 Hip Tau-5/AT270/p-Akt (32 s export)', NORM,
        'failed capillary (GAPDH not detected)' if a == '83' else '')
    add('6-month', a, g, 'hippocampus', 'p-tau AT270/total tau', ratio(hip_at270, hip_tau)[a], 'ratio of the two runs', 'per-animal
 ratio')

# ---------------------------------------------------------------- 12-month (rebuilt 19 Oct from the Compass exports)
for r in csv.DictReader(open(os.path.join(OUT, 'per_animal_12month_from_Compass.csv'))):
    assert GENO12[r['animal']] == r['genotype'], r
    ep = r['endpoint'].replace('total Akt (Akt-1 + Akt-2)', 'total Akt')
    norm = 'per-animal ratio' if r['run'].startswith('ratio') else ('(Akt-1 + Akt-2) area / same-capillary GAPDH area' if 'Akt' in 
r['endpoint'] else NORM)
    v = float(r['value']) if r['value'] not in ('', 'nan') else None
    add('12-month', r['animal'], r['genotype'], r['region'], ep, v, r['run'], norm, r['note'])

# ---------------------------------------------------------------- 12-month cortex: runs exported by Richard on 19 Oct (040321, 080
321, 150321)
NEW = os.path.join(ROOT, 'm12', 'new_exports')
m12_existing = collections.defaultdict(dict)
for r in rows:
    if r['cohort'] == '12-month' and r['region'] == 'cortex' and r['value'] != '':
        m12_existing[r['endpoint']][r['animal']] = float(r['value'])


def wes12(table, target, label, sum_targets=None):
    """Same QC rules as wes_values but for the 12-month runs; sample '90-2'/'96-2' are the 12-month animals 90/96,
```

```
    plain 80/83/89/90/93/96/100 are the 6-month Tg re-assay block."""
    sel = {}
    for (s, cap), v in table.items():
        if s.endswith('-2'): key = ('12', s[:-2])
        elif s in GENO12 and s not in ('90', '96'): key = ('12', s)
        elif s in GENO6 and GENO6[s] == 'Tg': key = ('6', s)
        else: continue
        sel[key] = (cap, v)
    gvals = [v['peaks']['GAPDH']['area'] for cap, v in sel.values() if v['peaks'].get('GAPDH', {}).get('area', 0) > 0]
    med = statistics.median(gvals)
    out = {}
    for key, (cap, v) in sel.items():
        g = v['peaks'].get('GAPDH', {}).get('area', 0.0)
        if g < FAIL_FRACTION * med:
            qc.append((label, f'{key[1]} ({key[0]}-month)', cap, f'failed capillary (GAPDH area {g:.0f}, run median {med:.0f}) -> a
ll peaks missing')); out[key] = None; continue
        if sum_targets:
            parts = [v['peaks'].get(t, {}).get('area', 0.0) for t in sum_targets]
            out[key] = sum(parts) / g
        else:
            t = v['peaks'].get(target, {}).get('area', 0.0)
            if t < 1:
                qc.append((label, f'{key[1]} ({key[0]}-month)', cap, f'{target} peak not found -> non-detect, missing')); out[key]
= None; continue
            out[key] = t / g
    return out


tg040 = parse_peaks(os.path.join(NEW, '040321_Total GSK-3', '2021-03-04_20-09-15_Total GSK-3_Tg2576_040321-DESKTOP-EQ7VVHQ_Export_V
arious', 'Peaks Named.txt'))
pa080 = parse_peaks(os.path.join(NEW, '080321_p-Akt p-Tau', '2021-03-08_17-25-21_p-Akt Tau AT270_080321_PS edited_Export_Various',
'Peaks Named.txt'))
ak150 = parse_peaks(os.path.join(NEW, '150321_Akt', '2021-03-15_14-04-40_total Akt_150321_Export_Various', 'Peaks Named.txt'))
c12 = {
    'total GSK-3a': (wes12(tg040, 'GSK-3alpha', '12-month cortex total GSK-3 040321'), '040321 total GSK-3 (GAPDH multiplexed)'),
    'total GSK-3b': (wes12(tg040, 'GSK-3beta', '12-month cortex total GSK-3 040321'), '040321 total GSK-3 (GAPDH multiplexed)'),
    'p-Akt Thr308': (wes12(pa080, 'p-Akt', '12-month cortex p-Akt 080321'), '080321 p-Akt/AT270 (GAPDH multiplexed)'),
    'p-tau AT270': (wes12(pa080, 'p-Tau At270', '12-month cortex AT270 080321'), '080321 p-Akt/AT270 (GAPDH multiplexed)'),
    'total Akt': (wes12(ak150, None, '12-month cortex total Akt 150321', sum_targets=['Akt1', 'Akt2']), '150321 total Akt (GAPDH mu
ltiplexed)'),
}
for ep, (vals, src) in c12.items():
    norm = '(Akt1 + Akt2) area / same-capillary GAPDH area' if ep == 'total Akt' else NORM
    for a in ORDER12:
        add('12-month', a, GENO12[a], 'cortex', ep, vals.get(('12', a)), src, norm)


def r12(num_ep, den_ep, new_ep):
    num = {a: v for (c, a), v in c12[num_ep][0].items() if c == '12'} if num_ep in c12 else m12_existing[num_ep]
    den = {a: v for (c, a), v in c12[den_ep][0].items() if c == '12'} if den_ep in c12 else m12_existing[den_ep]
    for a in ORDER12:
        v = (num.get(a) / den.get(a)) if num.get(a) and den.get(a) else None
        add('12-month', a, GENO12[a], 'cortex', new_ep, v, 'ratio of the two runs', 'per-animal ratio')


r12('p-Tyr279 GSK-3a', 'total GSK-3a', 'Tyr279/total GSK-3a')
r12('p-Tyr216 GSK-3b', 'total GSK-3b', 'Tyr216/total GSK-3b')
r12('p-Ser21 GSK-3a', 'total GSK-3a', 'Ser21/total GSK-3a')
r12('p-Ser9 GSK-3b', 'total GSK-3b', 'Ser9/total GSK-3b')
r12('p-Akt Thr308', 'total Akt', 'p-Akt/total Akt')
r12('p-tau AT270', 'total tau', 'p-tau AT270/total tau')

# 6-month Tg re-assayed within the March 2021 runs (for the within-run age comparison)
with open(os.path.join(OUT, 'six_vs_twelve_within_run_extra.csv'), 'w', newline='') as f:
    w = csv.writer(f); w.writerow(['endpoint', 'cohort', 'animal', 'genotype', 'value', 'run'])
    for ep, (vals, src) in c12.items():
        for (c, a), v in vals.items():
            if v is None: continue
            w.writerow([ep, f'{c}-month', a, 'Tg' if c == '6' else GENO12[a], f'{v:.6g}', src])

# ---------------------------------------------------------------- write
rows = [r for r in rows if r['value'] != '']
with open(os.path.join(OUT, 'master_per_animal_dataset.csv'), 'w', newline='') as f:
    w = csv.DictWriter(f, fieldnames=list(rows[0].keys())); w.writeheader(); w.writerows(rows)

with open(os.path.join(OUT, 'master_per_animal_dataset_QC.csv'), 'w', newline='') as f:
    w = csv.writer(f); w.writerow(['run / endpoint', 'animal', 'capillary', 'decision'])
    w.writerows(qc)

# wide workbook
import openpyxl
from openpyxl.styles import Font, Alignment, PatternFill
wb = openpyxl.Workbook(); wb.remove(wb.active)
EP_ORDER = ['total GSK-3a', 'total GSK-3b', 'p-Ser21 GSK-3a', 'p-Ser9 GSK-3b', 'Ser21/total GSK-3a', 'Ser9/total GSK-3b',
            'p-Tyr279 GSK-3a', 'p-Tyr216 GSK-3b', 'Tyr279/total GSK-3a', 'Tyr216/total GSK-3b',
            'total Akt', 'p-Akt Thr308', 'p-Akt/total Akt', 'total tau', 'p-tau S396', 'p-tau S396/total tau', 'p-tau AT270', 'p-ta
u AT270/total tau']
grey = PatternFill('solid', fgColor='EEEEEE')
for cohort, order, geno in (('6-month', ORDER6, GENO6), ('12-month', ORDER12, GENO12)):
    for region in ('cortex', 'hippocampus'):
        sub = [r for r in rows if r['cohort'] == cohort and r['region'] == region]
        if not sub:
            continue
        eps = [e for e in EP_ORDER if any(r['endpoint'] == e for r in sub)]
```

```
        ws = wb.create_sheet(f'{cohort} {region}')
        ws.append(['animal', 'genotype'] + eps)
        for c in ws[1]: c.font = Font(bold=True); c.alignment = Alignment(wrap_text=True, vertical='top')
        vals = {(r['animal'], r['endpoint']): float(r['value']) for r in sub}
        for a in order:
            if not any(k[0] == a for k in vals):
                continue
            ws.append([int(a), geno[a]] + [vals.get((a, e)) for e in eps])
        ws.append([]); ws.append(['source'] + [''] + [next((r['source_run'] for r in sub if r['endpoint'] == e), '') for e in eps])
        ws.append(['normalisation'] + [''] + [next((r['normalisation'] for r in sub if r['endpoint'] == e), '') for e in eps])
        for row in ws.iter_rows(min_row=ws.max_row - 1, max_row=ws.max_row):
            for c in row: c.fill = grey; c.alignment = Alignment(wrap_text=True, vertical='top'); c.font = Font(size=8)
        ws.column_dimensions['A'].width = 8; ws.column_dimensions['B'].width = 9
        for i in range(len(eps)): ws.column_dimensions[openpyxl.utils.get_column_letter(i + 3)].width = 14
        ws.freeze_panes = 'C2'
ws = wb.create_sheet('QC exclusions')
ws.append(['run / endpoint', 'animal', 'capillary', 'decision'])
for c in ws[1]: c.font = Font(bold=True)
for q in qc: ws.append(list(q))
ws.column_dimensions['A'].width = 40; ws.column_dimensions['D'].width = 90
ws = wb.create_sheet('README')
for line in __doc__.strip().splitlines(): ws.append([line])
ws.append([]); ws.append(['Genotypes (gel-verified 19 Oct 2026)'])
ws.append(['6-month WT', '77, 86, 87, 91, 95, 97, 98']); ws.append(['6-month Tg2576', '80, 83, 89, 90, 93, 96, 100'])
ws.append(['12-month WT', '16, 32, 74, 77, 78, 91, 92, 96']); ws.append(['12-month Tg2576', '19, 20, 34, 76, 90, 95'])
ws.append([]); ws.append(['Long format of the same data: master_per_animal_dataset.csv; exclusions: master_per_animal_dataset_QC.cs
v'])
ws.column_dimensions['A'].width = 120
wb.save(os.path.join(OUT, 'master_per_animal_dataset.xlsx'))
print(len(rows), 'rows;', len(qc), 'QC entries')
for q in qc: print('  QC', q)
```

### compass2.py

```python
"""Parsers for ProteinSimple Compass export tables, keyed by capillary.

Compass runs often load the same lysate in more than one capillary (different
primary antibodies), so a sample name is not a unique key.  Everything here is
keyed by (sample, capillary) and the GAPDH used for normalisation is always the
GAPDH peak of the same capillary.
"""
import csv, collections, xml.etree.ElementTree as ET

LADDER = {'Biot. Ladder'}


def _f(x):
    try:
        return float(x)
    except (TypeError, ValueError):
        return float('nan')


def parse_peaks(path):
    """'Peaks Named.txt' / 'Peaks.txt' -> OrderedDict[(sample, cap)] = {'primary':..., 'peaks': {name: {area,height,sn,pos,mw}}}

    Header names repeat ('Sample', 'Attribute'); the first occurrence of each is used,
    which is the sample name / the primary antibody / the capillary number."""
    rows = list(csv.reader(open(path, encoding='utf8', errors='replace'), delimiter='\t'))
    hdr = [h.strip('"') for h in rows[0]]
    ix = {}
    for i, h in enumerate(hdr):
        ix.setdefault(h, i)
    out = collections.OrderedDict()
    for r in rows[1:]:
        if len(r) < len(hdr) - 1:
            continue
        s = r[ix['Sample']].strip('"')
        if s in LADDER or s == '':
            continue
        cap = int(r[ix['Cap']])
        name = r[ix['Name']].strip('"')
        if name == '' or name.startswith('Ldr'):
            continue
        d = out.setdefault((s, cap), {'primary': r[ix['Primary']].strip('"'), 'peaks': {}})
        d['peaks'][name] = dict(area=_f(r[ix['Area']]), height=_f(r[ix['Height']]), sn=_f(r[ix['S/N']]),
                                pos=_f(r[ix['Position']]), mw=_f(r[ix['MW(kDa)']]))
    return out


def parse_groups_area(path):
    """'Capillary Groups Area.txt' (wide) -> OrderedDict[(sample, cap)] = {'primary':..., 'peaks': {name: {'area': v}}}"""
    rows = list(csv.reader(open(path, encoding='utf8', errors='replace'), delimiter='\t'))
    hdr = [h.strip('"') for h in rows[0]]
    out = collections.OrderedDict()
    for r in rows[1:]:
        if len(r) < 5:
            continue
        s = r[1].strip('"')
        if s == '' or s in LADDER:
            continue
        cap = int(r[3])
        d = out.setdefault((s, cap), {'primary': r[2].strip('"'), 'peaks': {}})
        for h, v in zip(hdr[4:], r[4:]):
            v = v.strip()
            if v == '':
                continue
            d['peaks'][h] = dict(area=_f(v))
    return out


def prism_tables(path):
    """GraphPad .pzfx -> list of (table title, [(column title, [values as str])])."""
    root = ET.parse(path).getroot()
    out = []
    for tb in root.iter('Table'):
        t = tb.find('Title')
        title = ''.join(t.itertext()).strip() if t is not None else ''
        cols = []
        for yc in tb.findall('YColumn'):
            ct = yc.find('Title')
            ct = ''.join(ct.itertext()).strip() if ct is not None else ''
            vals = []
            for sc in yc.findall('Subcolumn'):
                vals = [''.join(d.itertext()).strip() for d in sc.findall('d')]
            cols.append((ct, vals))
        out.append((title, cols))
    return out
```

### compose_prism_figures.py

```python
"""Assemble Figures 2, 4, 5, 6, S1 and S2 from the native Prism graph PDFs (vector), in the manuscript's layouts.
Every graph is placed at the same scale; plotting axes are aligned on their y-axis line and x-axis baseline."""
import json, pymupdf
D = '/mnt/user-data/uploads/Tg2576 GSK-3/Review_2026-11-09/graph_exports'
STRIP = '/home/claude/gsk3/src/image2_Fig2B_labels_corrected.png'
OUT = '/home/claude/gsk3/labels/out'
G = json.load(open('/home/claude/gsk3/figswap/geom.json'))
REG = '/usr/share/fonts/truetype/liberation/LiberationSans-Regular.ttf'
BOLD = '/usr/share/fonts/truetype/liberation/LiberationSans-Bold.ttf'
S = 0.675                      # one scale for every graph in every figure
W = 518.4                      # 7.2 in
LEFT = 54.4 * S                # widest tick+axis-title area left of the y-axis
PLOT = 90 * S                  # plotting width
STEP = LEFT + PLOT + 6.5       # column pitch
TITLE_Y = 16.6                 # baseline of Prism graph titles (source pt)
CROP = 21.0                    # source y below the title band (keeps top tick label)
_font = {}

def font(bold=False):
    k = BOLD if bold else REG
    if k not in _font: _font[k] = pymupdf.Font(fontfile=k)
    return _font[k]

def text(pg, x, y, s, size, bold=False, align='left'):
    f = font(bold); w = f.text_length(s, fontsize=size)
    if align == 'center': x -= w / 2
    pg.insert_text((x, y), s, fontsize=size, fontname='LSB' if bold else 'LSR', fontfile=BOLD if bold else REG)

def graph(pg, stem, ax_x, base_y, keep_title=True, title=None):
    """Place graph `stem` so its y-axis sits at ax_x and its x-axis at base_y. Returns top y of the placed graph."""
    g = G[stem]; src = pymupdf.open(f'{D}/{stem}.pdf')
    top = 0 if keep_title else CROP - (171.4 - g['xaxis_y'])   # pages without a title band are shifted up ~5.7 pt
    top = max(top, 0)
    clip = pymupdf.Rect(0, top, g['xaxis_x1'] + 6, g['h'])
    x0 = ax_x - g['yaxis_x'] * S; y0 = base_y - (g['xaxis_y'] - top) * S
    pg.show_pdf_page(pymupdf.Rect(x0, y0, x0 + clip.width * S, y0 + clip.height * S), src, 0, clip=clip)
    if title:                                                    # our own title, same size and place as Prism's
        ty = base_y - (g['xaxis_y'] - TITLE_Y - (g['xaxis_y'] - 171.4)) * S
        text(pg, ax_x + PLOT / 2, ty, title, 12 * S, align='center')
    return y0

ABOVE = (171.4 - 5.0) * S      # baseline to top of a titled graph
BELOW = (192 - 171.4) * S      # baseline to bottom of x labels

def block_label(pg, x, y, letter, name, sub, sites=None, stacked=False):
    """Paired sites are listed with a comma (never a slash, which reads as a ratio); '/' is kept only for real ratios."""
    text(pg, x, y + 10, letter, 12, bold=True)
    text(pg, x + 15, y + 9.5, name, 8.5, bold=True)
    if sites and stacked:
        text(pg, x + 15, y + 20, sites, 7.5)
        if sub: text(pg, x + 15, y + 30, sub, 7.5)
        return
    if sites:
        text(pg, x + 15 + font(True).text_length(name, fontsize=8.5) + 5, y + 9.5, sites, 7.5)
    if sub: text(pg, x + 15, y + 20, sub, 7.5)

def save(doc, name, h):
    final = pymupdf.open(); fp = final.new_page(width=W, height=h)
    fp.show_pdf_page(fp.rect, doc, 0, clip=pymupdf.Rect(0, 0, W, h))
    final.save(f'{OUT}/{name}.pdf', garbage=4, deflate=True)
    pix = fp.get_pixmap(dpi=600); pix.save(f'{OUT}/{name}.png')
    print(name, f'{W/72:.2f} x {h/72:.2f} in', pix.width, pix.height)

# ------------------------------------------------------------------ Figure 2
def fig2():
    doc = pymupdf.open(); pg = doc.new_page(width=W, height=2000)
    strip_h = W * 300 / 1074
    from PIL import Image
    im = Image.open(STRIP).convert('RGB').crop((0, 0, 1074, 300)); im.save('/tmp/claude-0/strip.png')
    pg.insert_image(pymupdf.Rect(0, 4, W, 4 + strip_h), filename='/tmp/claude-0/strip.png')
    y = 4 + strip_h + 8
    pg.draw_line((10, y), (W - 10, y), color=(0.75, 0.75, 0.75), width=0.6)
    L = 92; ax = [L + LEFT + i * STEP + (10 if i >= 2 else 0) for i in range(4)]
    y += 22
    text(pg, 6, y, '6 months', 10, bold=True)
    for (a, b), name in (((ax[0], ax[1]), 'Cortex'), ((ax[2], ax[3]), 'Hippocampus')):
        text(pg, (a - LEFT + b + PLOT) / 2, y, name, 10, bold=True, align='center')
        pg.draw_line((a - LEFT + 4, y + 5), (b + PLOT, y + 5), color=(0, 0, 0), width=0.7)
    y += 10
    SER, TYR = 'p-Ser21, p-Ser9', 'p-Tyr279, p-Tyr216'
    rows = [('D', 'Total GSK-3', None, 'Normalised to GAPDH', 'F2D', 'total_GSK_3a', 'total_GSK_3b'),
            ('E', 'Inhibitory sites', SER, 'Normalised to GAPDH', 'F2E', 'p_Ser21_GSK_3a', 'p_Ser9_GSK_3b'),
            ('F', 'Inhibitory sites', SER, 'Phospho / total', 'F2F', 'Ser21_total_GSK_3a', 'Ser9_total_GSK_3b'),
            ('G', 'Activating sites', TYR, 'Normalised to GAPDH', 'F2G', 'p_Tyr279_GSK_3a', 'p_Tyr216_GSK_3b'),
            ('H', 'Activating sites', TYR, 'Phospho / total', 'F2H', 'Tyr279_total_GSK_3a', 'Tyr216_total_GSK_3b')]
    for k, (L_, name, sites, sub, P, a, b) in enumerate(rows):
        base = y + ABOVE
        for i, stem in enumerate([f'{P}_cortex_{a}', f'{P}_cortex_{b}', f'{P}_hippocampus_{a}', f'{P}_hippocampus_{b}']):
            graph(pg, stem, ax[i], base)
        if k: pg.draw_line((10, y - 6.5), (W - 10, y - 6.5), color=(0.85, 0.85, 0.85), width=0.5)
        block_label(pg, 6, y + 2, L_, name, sub, sites=sites, stacked=True)
        y = base + BELOW + 10
    save(doc, 'Figure2_6month_GSK3_Prism', y)
```

```
# ------------------------------------------------------------------ blocks of graphs with a label above (Figs 4, 5, S1)
def block_grid(name, header, blocks, per_row=2, keep_title=True, titles=None, gap_blocks=22):
    """blocks: (letter, name, sub, [stems], [own titles or None])"""
    doc = pymupdf.open(); pg = doc.new_page(width=W, height=2000)
    ncol = max(len(b[3]) for b in blocks) * per_row
    used = ncol * STEP - 6.5 + (per_row - 1) * gap_blocks
    x_start = (W - used) / 2
    y = 6 + 12; text(pg, 6, y, header, 10, bold=True); y += 8
    for r in range(0, len(blocks), per_row):
        row = blocks[r:r + per_row]
        lab_y = y
        has_own = any(b[4] for b in row)
        base = lab_y + 26 + (ABOVE if keep_title or has_own else (171.4 - CROP) * S)
        for j, (L_, nm, sub, stems, own) in enumerate(row):
            bx = x_start + j * (len(stems) * STEP + gap_blocks)
            for i, stem in enumerate(stems):
                t = own[i] if own else None
                graph(pg, stem, bx + LEFT + i * STEP, base, keep_title=keep_title and not t, title=t)
            nm, st = nm if isinstance(nm, tuple) else (nm, None)
            block_label(pg, bx - 2, lab_y, L_, nm, sub, sites=st)
        y = base + BELOW + 14
    save(doc, name, y - 4)

def fig4():
    R = ['Cortex', 'Hippocampus']
    def two(P, e): return [f'{P}_cortex_{e}', f'{P}_hippocampus_{e}']
    blocks = [('A', 'Total Akt', 'Normalised to GAPDH', two('F4A', 'total_Akt'), R),
              ('B', 'Total tau', 'Normalised to GAPDH', two('F4B', 'total_tau'), R),
              ('C', 'p-Akt Thr308', 'Normalised to GAPDH', two('F4C', 'p_Akt_Thr308'), R),
              ('D', 'p-Akt Thr308', 'Phospho / total Akt', two('F4D', 'p_Akt_total_Akt'), R),
              ('E', 'p-tau Ser396', 'Normalised to GAPDH', two('F4E', 'p_tau_S396'), R),
              ('F', 'p-tau Ser396', 'Phospho / total tau', two('F4F', 'p_tau_S396_total_tau'), R),
              ('G', 'p-tau Thr181 (AT270)', 'Normalised to GAPDH', two('F4G', 'p_tau_AT270'), R),
              ('H', 'p-tau Thr181 (AT270)', 'Phospho / total tau', two('F4H', 'p_tau_AT270_total_tau'), R)]
    block_grid('Figure4_6month_Akt_tau_Prism', '6 months', blocks, keep_title=False)

def fig5():
    blocks = [('A', 'Total GSK-3', 'Cortex, normalised to GAPDH', ['F5A_cortex_total_GSK_3a', 'F5A_cortex_total_GSK_3b'], None),
              ('B', ('Inhibitory sites', 'p-Ser21, p-Ser9'), 'Cortex, normalised to GAPDH', ['F5B_cortex_p_Ser21_GSK_3a', 'F5B_cort
ex_p_Ser9_GSK_3b'], None),
              ('C', ('Inhibitory sites', 'p-Ser21, p-Ser9'), 'Cortex, phospho / total', ['F5C_cortex_Ser21_total_GSK_3a', 'F5C_cort
ex_Ser9_total_GSK_3b'], None),
              ('D', ('Activating sites', 'p-Tyr279, p-Tyr216'), 'Cortex, normalised to GAPDH', ['F5D_cortex_p_Tyr279_GSK_3a', 'F5D_
cortex_p_Tyr216_GSK_3b'], None),
              ('E', ('Activating sites', 'p-Tyr279, p-Tyr216'), 'Cortex, phospho / total', ['F5E_cortex_Tyr279_total_GSK_3a', 'F5E_
cortex_Tyr216_total_GSK_3b'], None),
              ('F', ('Activating sites', 'p-Tyr279, p-Tyr216'), 'Hippocampus, normalised to GAPDH', ['F5F_hippocampus_p_Tyr279_GSK_
3a', 'F5F_hippocampus_p_Tyr216_GSK_3b'], None)]
    block_grid('Figure5_12month_GSK3_Prism', '12 months', blocks)

def figS1():
    blocks = [('A', 'Total GSK-3', 'Normalised to GAPDH', ['FS1A_cortex_total_GSK_3a', 'FS1A_cortex_total_GSK_3b'], None),
              ('B', ('Activating sites', 'p-Tyr279, p-Tyr216'), 'Normalised to GAPDH', ['FS1B_cortex_p_Tyr279_GSK_3a', 'FS1B_cortex
_p_Tyr216_GSK_3b'], None),
              ('C', ('Activating sites', 'p-Tyr279, p-Tyr216'), 'Phospho / total', ['FS1C_cortex_Tyr279_total_GSK_3a', 'FS1C_cortex
_Tyr216_total_GSK_3b'], None),
              ('D', ('Inhibitory sites', 'p-Ser21, p-Ser9'), 'Normalised to GAPDH', ['FS1D_cortex_p_Ser21_GSK_3a', 'FS1D_cortex_p_S
er9_GSK_3b'], None),
              ('E', 'Akt', 'Total (GAPDH) and p-Thr308 / total', ['FS1E_cortex_total_Akt', 'FS1E_cortex_p_Akt_total_Akt'], ['Total 
Akt', 'p-Akt / total']),
              ('F', 'Tau', 'Total (GAPDH) and p-Ser396 / total', ['FS1F_cortex_total_tau', 'FS1F_cortex_p_tau_S396_total_tau'], ['T
otal tau', 'p-Ser396 / total']),
              ('G', 'p-tau', 'Normalised to GAPDH', ['FS1G_cortex_p_tau_S396', 'FS1G_cortex_p_tau_AT270'], ['p-Ser396', 'p-Thr181']
)]
    block_grid('FigureS1_age_within_run_Prism', 'Tg2576 cortex, 6 vs 12 months (same Wes runs, March 2021)', blocks)

# ------------------------------------------------------------------ one graph per block (Fig 6, S2)
def singles(name, header, blocks, per_row):
    doc = pymupdf.open(); pg = doc.new_page(width=W, height=2000)
    pitch = (W - 8) / per_row
    y = 18; text(pg, 6, y, header, 10, bold=True); y += 8
    for r in range(0, len(blocks), per_row):
        base = y + 28 + (171.4 - CROP) * S
        for j, (L_, nm, sub, stem) in enumerate(blocks[r:r + per_row]):
            bx = 6 + j * pitch
            graph(pg, stem, bx + 4 + LEFT, base, keep_title=False)
            block_label(pg, bx, y, L_, nm, sub)
        y = base + BELOW + 16
    save(doc, name, y - 6)

def fig6():
    b = [('A', 'Total Akt', 'Normalised to GAPDH', 'F6A_cortex_total_Akt'), ('B', 'Total tau', 'Normalised to GAPDH', 'F6B_cortex_t
otal_tau'),
         ('C', 'p-Akt Thr308', 'Normalised to GAPDH', 'F6C_cortex_p_Akt_Thr308'), ('D', 'p-Akt Thr308', 'Phospho / total Akt', 'F6D
_cortex_p_Akt_total_Akt'),
         ('E', 'p-tau Ser396', 'Normalised to GAPDH', 'F6E_cortex_p_tau_S396'), ('F', 'p-tau Ser396', 'Phospho / total tau', 'F6F_c
ortex_p_tau_S396_total_tau'),
         ('G', 'p-tau Thr181 (AT270)', 'Normalised to GAPDH', 'F6G_cortex_p_tau_AT270'), ('H', 'p-tau Thr181 (AT270)', 'Phospho / t
otal tau', 'F6H_cortex_p_tau_AT270_total_tau')]
    singles('Figure6_12month_Akt_tau_Prism', '12 months, cortex', b, 4)

def figS2():
    b = [('A', 'Total GSK-3α', 'Normalised to GAPDH', 'FS2A_hippocampus_total_GSK_3a'), ('B', 'Total GSK-3β', 'Normalised to GAPDH'
```

```
, 'FS2B_hippocampus_total_GSK_3b'),
         ('C', 'p-Tyr279 GSK-3α', 'Phospho / total', 'FS2C_hippocampus_Tyr279_total_GSK_3a'), ('D', 'p-Tyr216 GSK-3β', 'Phospho / t
otal', 'FS2D_hippocampus_Tyr216_total_GSK_3b'),
         ('E', 'Total Akt', 'Normalised to GAPDH', 'FS2E_hippocampus_total_Akt')]
    singles('FigureS2_12month_hippocampus_Prism', '12 months, hippocampus', b, 5)

if __name__ == '__main__':
    fig2(); fig4(); fig5(); fig6(); figS1(); figS2()
```

### stats_and_forest_2026-10-19.py

```python
"""Statistics table and forest plot from master_per_animal_dataset.csv (Tg2576 GSK-3 paper).

For every cohort x region x endpoint: n, geometric and arithmetic Tg/WT, Welch t, exact Mann-Whitney,
Hedges g with 95 % CI (Hedges & Olkin), Benjamini-Hochberg q within cohort.
Outputs: statistics_table_2026-10-19.xlsx / .csv, Figure7_forest (6-month cortex, 6-month hippocampus, 12-month cortex) and FigureS
3_forest_12month_hippocampus
"""
import csv, collections, numpy as np, os
from scipy import stats
import matplotlib
matplotlib.use('Agg')
import matplotlib.pyplot as plt

OUT = '/mnt/user-data/outputs'
rows = list(csv.DictReader(open(os.path.join(OUT, 'master_per_animal_dataset.csv'))))

ORDER = ['total GSK-3a', 'total GSK-3b', 'p-Ser21 GSK-3a', 'p-Ser9 GSK-3b', 'Ser21/total GSK-3a', 'Ser9/total GSK-3b',
         'p-Tyr279 GSK-3a', 'p-Tyr216 GSK-3b', 'Tyr279/total GSK-3a', 'Tyr216/total GSK-3b',
         'total Akt', 'p-Akt Thr308', 'p-Akt/total Akt',
         'total tau', 'p-tau S396', 'p-tau S396/total tau', 'p-tau AT270', 'p-tau AT270/total tau']
LABEL = {'total GSK-3a': 'Total GSK-3α', 'total GSK-3b': 'Total GSK-3β', 'p-Ser21 GSK-3a': 'p-Ser21 GSK-3α', 'p-Ser9 GSK-3b': 'p-Se
r9 GSK-3β',
         'Ser21/total GSK-3a': 'p-Ser21 / total α', 'Ser9/total GSK-3b': 'p-Ser9 / total β', 'p-Tyr279 GSK-3a': 'p-Tyr279 GSK-3α',
         'p-Tyr216 GSK-3b': 'p-Tyr216 GSK-3β', 'Tyr279/total GSK-3a': 'p-Tyr279 / total α', 'Tyr216/total GSK-3b': 'p-Tyr216 / tota
l β',
         'total Akt': 'Total Akt', 'p-Akt Thr308': 'p-Akt Thr308', 'p-Akt/total Akt': 'p-Akt / total Akt', 'total tau': 'Total tau'
,
         'p-tau S396': 'p-tau Ser396', 'p-tau S396/total tau': 'p-tau Ser396 / total tau', 'p-tau AT270': 'p-tau Thr181 (AT270)',
         'p-tau AT270/total tau': 'p-tau Thr181 / total tau'}
GROUP = {e: ('GSK-3' if 'GSK' in e else 'Akt' if 'Akt' in e else 'tau') for e in ORDER}


def hedges_g(t, w):
    n1, n2 = len(t), len(w)
    sp = np.sqrt(((n1 - 1) * t.var(ddof=1) + (n2 - 1) * w.var(ddof=1)) / (n1 + n2 - 2))
    d = (t.mean() - w.mean()) / sp
    J = 1 - 3 / (4 * (n1 + n2) - 9)
    g = d * J
    se = np.sqrt((n1 + n2) / (n1 * n2) + g ** 2 / (2 * (n1 + n2)))
    return g, g - 1.96 * se, g + 1.96 * se


def bh(p):
    p = np.asarray(p); m = len(p); o = np.argsort(p); q = np.empty(m)
    prev = 1.0
    for rank, i in zip(range(m, 0, -1), o[::-1]):
        prev = min(prev, p[i] * m / rank); q[i] = prev
    return q


data = collections.defaultdict(lambda: {'WT': [], 'Tg': []})
for r in rows:
    data[(r['cohort'], r['region'], r['endpoint'])][r['genotype']].append(float(r['value']))

res = []
for (cohort, region, ep), d in data.items():
    w, t = np.array(d['WT']), np.array(d['Tg'])
    if len(w) < 3 or len(t) < 3:
        continue
    g, lo, hi = hedges_g(t, w)
    res.append(dict(cohort=cohort, region=region, endpoint=ep, label=LABEL[ep], group=GROUP[ep],
                    n_WT=len(w), n_Tg=len(t), mean_WT=w.mean(), sd_WT=w.std(ddof=1), mean_Tg=t.mean(), sd_Tg=t.std(ddof=1),
                    ratio=t.mean() / w.mean(), gm_ratio=np.exp(np.log(t).mean() - np.log(w).mean()),
                    p_welch=stats.ttest_ind(t, w, equal_var=False).pvalue,
                    p_mw=stats.mannwhitneyu(t, w, alternative='two-sided', method='exact').pvalue,
                    g=g, g_lo=lo, g_hi=hi))
for cohort in ('6-month', '12-month'):
    idx = [i for i, r in enumerate(res) if r['cohort'] == cohort]
    q = bh([res[i]['p_welch'] for i in idx])
    for i, qq in zip(idx, q): res[i]['q_BH'] = qq
res.sort(key=lambda r: (r['cohort'] != '6-month', r['region'] != 'cortex', ORDER.index(r['endpoint'])))

cols = ['cohort', 'region', 'endpoint', 'n_WT', 'n_Tg', 'mean_WT', 'sd_WT', 'mean_Tg', 'sd_Tg', 'ratio', 'gm_ratio', 'p_welch', 'p_
mw', 'q_BH', 'g', 'g_lo', 'g_hi']
with open(os.path.join(OUT, 'statistics_table_2026-10-19.csv'), 'w', newline='') as f:
    wr = csv.DictWriter(f, fieldnames=cols, extrasaction='ignore'); wr.writeheader()
    for r in res: wr.writerow({k: (f'{v:.4g}' if isinstance(v, float) else v) for k, v in r.items() if k in cols})

import openpyxl
from openpyxl.styles import Font, PatternFill, Alignment
wb = openpyxl.Workbook(); ws = wb.active; ws.title = 'all endpoints'
hdr = ['Cohort', 'Region', 'Endpoint', 'n WT', 'n Tg', 'WT mean', 'WT SD', 'Tg mean', 'Tg SD', 'Tg/WT (means)', 'Tg/WT (geometric)'
, 'p Welch t', 'p Mann-Whitney (exact)', 'q (BH, within cohort)', "Hedges' g", 'g 95% CI low', 'g 95% CI high']
ws.append(hdr)
for c in ws[1]: c.font = Font(bold=True); c.alignment = Alignment(wrap_text=True, vertical='top')
hi = PatternFill('solid', fgColor='FFF2CC')
for r in res:
    ws.append([r['cohort'], r['region'], r['label'], r['n_WT'], r['n_Tg'], round(r['mean_WT'], 4), round(r['sd_WT'], 4), round(r['m
ean_Tg'], 4), round(r['sd_Tg'], 4),
               round(r['ratio'], 3), round(r['gm_ratio'], 3), round(r['p_welch'], 4), round(r['p_mw'], 4), round(r['q_BH'], 3), rou
nd(r['g'], 2), round(r['g_lo'], 2), round(r['g_hi'], 2)])
    if r['q_BH'] < 0.05:
        for c in ws[ws.max_row]: c.fill = hi
```

```
ws.freeze_panes = 'D2'
for i, wdt in enumerate([9, 12, 24, 6, 6, 9, 9, 9, 9, 10, 10, 10, 12, 12, 9, 9, 9]): ws.column_dimensions[openpyxl.utils.get_column
_letter(i + 1)].width = wdt
ws2 = wb.create_sheet('notes')
for line in ['Source: master_per_animal_dataset.csv (gel-verified genotypes; same-capillary GAPDH normalisation; failed capillaries
 and non-detects excluded).',
             'Welch t on raw values; exact Mann-Whitney; Hedges g with 95 % CI (Hedges & Olkin 1985); Benjamini-Hochberg q computed
 within each cohort over all its endpoints.',
             'Rows shaded yellow: q < 0.05.', 'Ratios of means are Tg mean / WT mean; geometric ratio = exp(mean log Tg - mean log 
WT).',
             '12-month hippocampus: p-Akt, tau and p-tau endpoints omitted (did not pass QC; see 12month_label_check_2026-10-19.md)
.']:
    ws2.append([line])
ws2.column_dimensions['A'].width = 140
wb.save(os.path.join(OUT, 'statistics_table_2026-10-19.xlsx'))

# ---------------------------------------------------------------- forest plot
INK = '#1f1f1f'; MUTED = '#8a8a8a'; GRID = '#dedede'
plt.rcParams.update({'font.family': 'DejaVu Sans', 'font.size': 8, 'axes.spines.top': False, 'axes.spines.right': False})
from matplotlib.lines import Line2D


def forest(panels, order, fname, width, caption):
    """One column per (cohort, region); rows = endpoints in `order`; only endpoints present in every panel are drawn, so no blanks.
"""
    fig, axes = plt.subplots(1, len(panels), figsize=(width, 0.3 * len(order) + (1.9 if len(panels) == 1 else 0.9)), sharey=True, g
ridspec_kw={'wspace': 0.08}, squeeze=False)
    axes = axes[0]
    groups = {}
    for i, e in enumerate(order): groups.setdefault(GROUP[e], [i, i])[1] = i
    for ax, (cohort, region) in zip(axes, panels):
        sub = {r['endpoint']: r for r in res if r['cohort'] == cohort and r['region'] == region}
        ax.axvline(0, color=MUTED, lw=0.8, zorder=1)
        for k, (gname, (a, b)) in enumerate(groups.items()):
            if k % 2 == 0: ax.axhspan(a - 0.5, b + 0.5, color='#f5f5f5', zorder=0)
        for i, ep in enumerate(order):
            r = sub[ep]
            sig = r['q_BH'] < 0.05; nom = r['p_welch'] < 0.05
            ax.plot([r['g_lo'], r['g_hi']], [i, i], color=INK, lw=1.2, solid_capstyle='butt', zorder=3)
            ax.plot(r['g'], i, marker='o', ms=6.5 if sig else 5.5, mfc='#2a78d6' if sig else ('white' if not nom else '#a9c8ee'), m
ec='#2a78d6' if (sig or nom) else INK, mew=1.1, zorder=4)
            ax.text(7.0, i, f"{r['gm_ratio']:.2f}×", va='center', ha='right', fontsize=7, color=INK if nom else MUTED)
        ax.set_xlim(-4.2, 7.1); ax.set_ylim(len(order) - 0.5, -0.5)
        ax.set_xticks([-3, -2, -1, 0, 1, 2, 3, 4, 5]); ax.tick_params(axis='x', labelsize=7, colors=INK); ax.tick_params(axis='y', 
length=0)
        ax.grid(axis='x', color=GRID, lw=0.6, zorder=0); ax.set_axisbelow(True)
        ax.spines['left'].set_visible(False); ax.spines['bottom'].set_color(MUTED)
        nWT = sorted({r['n_WT'] for r in sub.values() if r['endpoint'] in order}); nTg = sorted({r['n_Tg'] for r in sub.values() if
 r['endpoint'] in order})
        rg = lambda v: f"{v[0]}" if len(v) == 1 else f"{v[0]}-{v[-1]}"
        ax.set_title(f"{cohort.replace('-month', ' months')}, {region}\nWT n = {rg(nWT)}, Tg2576 n = {rg(nTg)}", fontsize=9, loc='l
eft', color=INK)
        ax.set_xlabel("Hedges' g (Tg2576 − WT)", fontsize=8, color=INK)
        ax.text(7.0, -1.15, 'Tg/WT', ha='right', va='bottom', fontsize=7, color=MUTED, clip_on=False)
    axes[0].set_yticks(range(len(order))); axes[0].set_yticklabels([LABEL[e] for e in order], fontsize=8, color=INK)
    leg = [Line2D([0], [0], marker='o', color='#2a78d6', mfc='#2a78d6', ms=6.5, lw=0, label='q < 0.05 (BH, within cohort)'),
           Line2D([0], [0], marker='o', color='#2a78d6', mfc='#a9c8ee', ms=5.5, lw=0, label='p < 0.05, q ≥ 0.05'),
           Line2D([0], [0], marker='o', color=INK, mfc='white', ms=5.5, lw=0, label='p ≥ 0.05')]
    narrow = len(panels) == 1
    axes[len(axes) // 2].legend(handles=leg, loc='upper center', bbox_to_anchor=(0.5 if narrow else (0.5 if len(axes) % 2 else 1.04
), -0.22 if narrow else -0.16), ncol=1 if narrow else 3, frameon=False, fontsize=7.5)
    fig.tight_layout()
    fig.savefig(os.path.join(OUT, fname + '.png'), dpi=300, bbox_inches='tight'); fig.savefig(os.path.join(OUT, fname + '.pdf'), bb
ox_inches='tight'); plt.close(fig)


forest([('6-month', 'cortex'), ('6-month', 'hippocampus'), ('12-month', 'cortex')], ORDER, 'Figure7_forest', 9.6, '')
HIP12 = [e for e in ORDER if ('12-month', 'hippocampus', e) in {(r['cohort'], r['region'], r['endpoint']) for r in res}]
forest([('12-month', 'hippocampus')], HIP12, 'FigureS3_forest_12month_hippocampus', 4.2, '')

print(f"{'cohort':9s}{'region':12s}{'endpoint':26s}{'n':>6s}{'Tg/WT':>7s}{'p_W':>7s}{'p_MW':>7s}{'q':>7s}{'g':>6s}")
for r in res:
    print(f"{r['cohort']:9s}{r['region']:12s}{r['endpoint']:26s}{r['n_WT']}/{r['n_Tg']:<4d}{r['ratio']:7.2f}{r['p_welch']:7.3f}{r['
p_mw']:7.3f}{r['q_BH']:7.3f}{r['g']:6.2f}")
```
